# Histidine reprograms TCR-pMHC mechano-sensitivity through chemically versatile interactions

**DOI:** 10.64898/2026.12.06.771672

**Authors:** Siqi Wu, Anhui Wang, Lan Li, Sifan Wang, Lijuan Chen, Zihuan Yang, Mengke Pang, Biling Pei, Mingyu Fan, Yuhan Wang, Junshuang Liu, Xiaojing Wang, Bo Sun, Jian Chen, Guohui Li, Xiang Zhao

## Abstract

Histidine scanning represents a valuable approach for identifying engineering hotspots within T cell receptors (TCRs) aimed at enhancing TCR activation while minimizing off-target toxicity. Nevertheless, the precise biochemical mechanisms by which histidine mediates specific interactions with peptide-major histocompatibility complexes (pMHC) remain unclear. In this study, we demonstrate that histidine functions as a mechanical regulator that modulates TCR-pMHC mechano-sensitivity through a range of chemically versatile interactions. Specifically, the histidine side chain engages in salt bridges, hydrogen bonds, and π-π interactions with pMHC molecules. Importantly, TCRs bearing histidine mutations continue to require peptide engagement to maintain specificity. Molecular dynamic simulations could predict hotspots for histidine-based mechano-sensitization of TCRs. These findings offer a mechanistic insight into how histidine engineering can enhance the efficacy and specificity of TCR-T cell therapies.

## Introduction

The T cell receptor (TCR) engages with peptide-major histocompatibility complex (pMHC) molecules to initiate TCR signaling cascades and subsequent T cell effector functions. TCRs are highly sensitive receptors capable of discriminating between peptide ligands differing by as little as a single amino acid residue. Various biochemical parameters have been proposed to correlate with TCR signaling potency, including three-dimensional (3D) binding affinity, 3D association and dissociation rates, two-dimensional (2D) binding affinity, and confinement time, among others^1–9^.

TCR-based cellular therapies have been developed to exploit TCR recognition of tumor-associated antigens, directing T cells to eliminate malignant cells. These therapies can be further enhanced by cytokine overexpression and modulation of neuro-immune interactions^10–13^. Given that many tumor antigens are self-peptides, wild-type TCRs often exhibit tolerance toward these antigens, necessitating protein engineering approaches to augment TCR signaling strength. Analogous to antibody engineering, affinity maturation strategies have been applied to TCRs, culminating in the first FDA-approved TCR-based T cell engager (TCE) and TCR-T cell therapies^14^. However, affinity maturation can also induce off-target toxicities affecting healthy tissues^15–17^. Notably, several studies have demonstrated that 3D affinity measurements alone do not reliably predict TCR signaling strength^18–21^.

Recent evidence suggests that TCRs function as mechanosensors, forming catch bonds with pMHC ligands^22,23^. Application of approximately 10 piconewtons (pN) of shear force to the TCR-pMHC complex prolongs the interaction duration, termed the peak bond lifetime. This peak bond lifetime correlates with TCR signaling strength^19–21^. Consequently, catch bond engineering has been proposed to enhance the peak bond lifetime between TCR variants and pMHC, thereby increasing signaling strength while maintaining low 3D affinity to minimize off-target effects. For instance, the affinity-matured A3A TCR exhibits improved binding to the tumor antigen HLA-A1-MAGEA3 relative to the wild-type (WT) TCR but also displays off-target toxicity toward the cardiac antigen TITIN. In contrast, catch bond-engineered variants such as 94a-14 and D28H+F51H demonstrate enhanced tumor antigen recognition without off-target toxicity toward TITIN or other human peptides^19,20^. Importantly, histidine scanning represents a catch bond engineering strategy applicable to both human and murine TCRs targeting diverse antigens, and does not require prior structural information for library design^20^. This approach involves systematic histidine point mutations within the complementarity-determining regions (CDRs) to identify hotspots that enhance TCR signaling strength. Although each TCR typically harbors approximately ten histidine-engineering hotspots, the biochemical mechanisms by which histidine residues establish interactions with pMHC and preserve cross-reactivity profiles akin to WT TCRs remain unclear.

In this study, we demonstrate that histidine functions as a mechanical regulator that enhances TCR triggering and preserves antigen specificity through chemically versatile interactions. Utilizing structural analyses, molecular dynamics simulations, TCR activation assays, and single-molecule optical trap-based catch bond measurements, we elucidate the underlying mechanisms. We found that histidine mutagenesis could promote formation of salt bridges, hydrogen bonds, and π-π stacking with pMHC. We show that both histidine engineering and affinity maturation enhance TCR activation via catch bond formation but operate through distinct mechanical pathways. Histidine mutations promote precise peptide recognition, whereas the bulky VRPY mutation in A3A shifts binding stress toward the HLA backbone, resulting in off-target toxicity. Molecular dynamic simulation could be employed to predict hotspots of mechano-sensitization by histidine mutagenesis. This work elucidates how histidine engineering achieves robust tumor antigen recognition while maintaining stringent mechanical specificity. Our findings provide a mechanistic rationale for histidine scanning-based catch bond engineering and offer insights for the rational design of TCRs in TCR-T cell therapies.

## Results

### Hydrophobic amino acid to histidine mutagenesis

Amino acids with diverse side chain chemistries can be substituted with histidine to potentiate TCR signaling. We first examined how mutating hydrophobic residues to histidine strengthens TCR-pMHC interactions. The TCR55 binds HLA-B35-HIVpol with high affinity but lacks activation due to slip bond formation rather than catch bond formation^18^. The TCR55α-A98H mutation was previously shown to enhance activation by converting slip bonds into catch bonds^19^. We introduced the A98H mutation into the crystal structure of TCR55 bound to HLA-B35-HIVpol (PDB ID: 6BJ3)^18^ and analyzed the AlphaFold3-predicted complex structure. Screening for potential hydrogen bonds, salt bridges, or π-π interactions within 7 Å revealed that the H98 side chain in TCR55α may form new hydrogen bonds with Q65 and T69 residues in HLA-B35 (Figure 1A). Additionally, α-A98H formed a salt bridge with E5 of the HIVpol peptide via side-chain atoms (Figure 1B). Steered molecular dynamics (SMD) simulations under shear force previously suggested catch bond formation between TCR55α-A98H and B35-T69^20^. Then we tested the B35-Q65A, B35-T69A and HIVpol-E5A mutations, and found that HIVpol-E5A markedly reduced the activation of TCR55a-A98H (Figure 1C). Functional assays with B35-Q65A, B35-T69I, and HIVpol-E5A mutants demonstrated that HIVpol-E5A markedly reduced TCR55α-A98H activation (Figure 1C), and B35-Q65A and B35-T69I significantly decreased activation.

**Figure 1.**
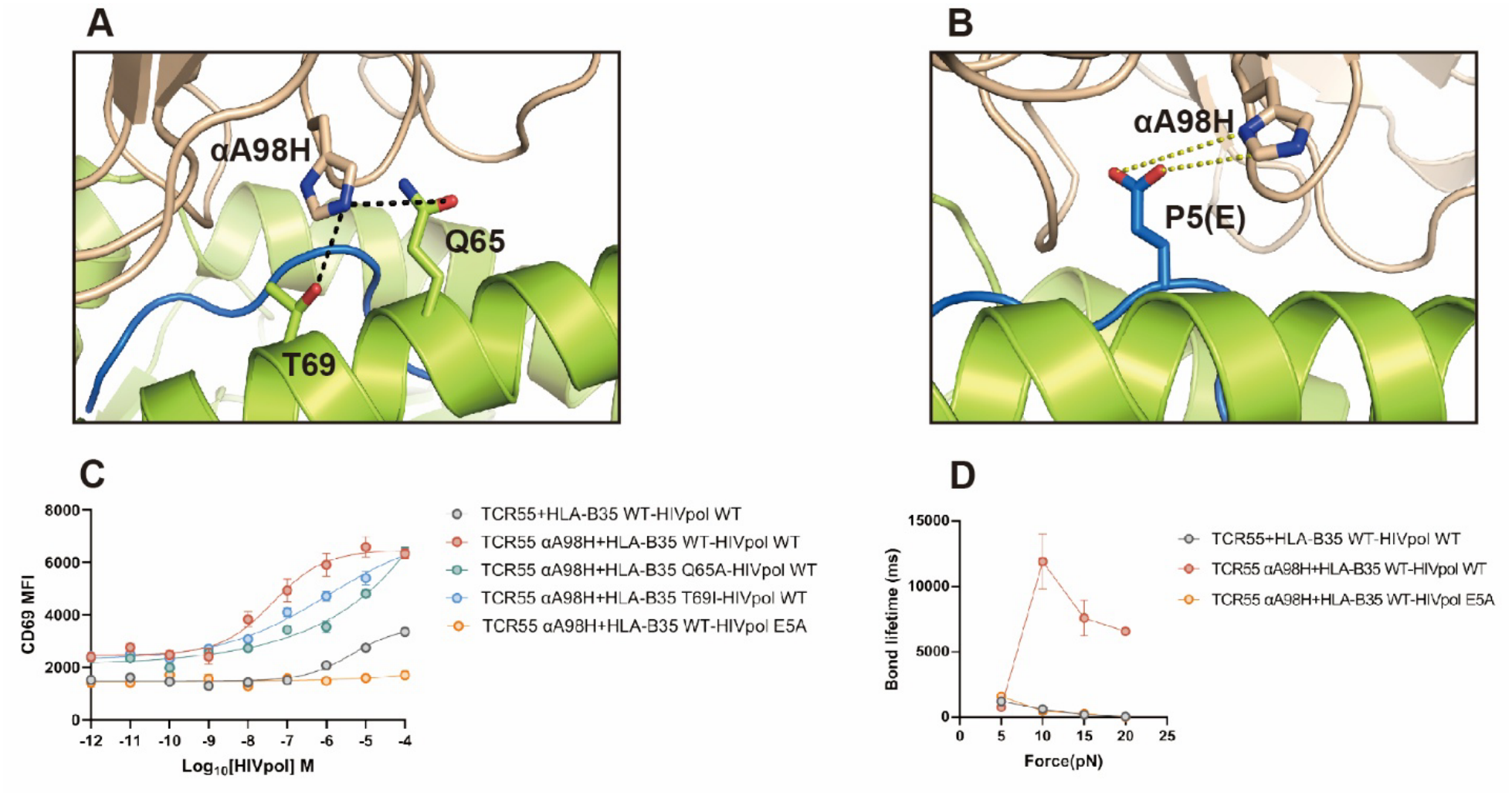
Hydrophobic-to-histidine mutagenesis enhances TCR activation and catch-bond formation. (A) AF3-predicted structure of the HLA-B35-HIVpol-TCR55α-A98H complex. The introduced H98 forms hydrogen bonds (black dashed lines) with HLA-B35 residues Q65 and T69. Color coding: TCR (wheat), MHC (splitpea), and peptide (marine). (B) AF3-predicted structure showing a salt bridge (yellow dashed line) formed between the TCR55α-H98 side chain and the HIVpol peptide residue E5 (C) Activation of TCR-transduced SKW3 cells expressing TCR55α-A98H against HLA-B35 mutants (Q65A and T69A) and the HIVpol peptide mutant (E5A) in the context of HIVpol presentation. (D) Catch-bond measurements of TCR55α-A98H interacting with HLA-B35-HIVpol E5A variants. Bond lifetime is plotted as a function of calibrated force. The peak bond lifetime occurs at 5–20 pN. (C) Data are representative of three experiments. (C-D) Data are shown as means ± SD of technical triplicates

We measured the catch bond strength between TCR55a-A98H and HLA-B35 mutant-HIVpol variants. By using TCR-transduced SKW3 cells, the relationship between calibrated force and bond lifetime exhibited typical catch bond behavior, characterized by an extended bond life time with increased force. The peak bond lifetime was observed at a force of 5-20 pN. To our expect, catch bond measurement also showed that HIVpol-E5A reduced catch bonds level (Figure 1D). Therefore, hydrophobic to histidine mutagenesis could enhance TCR signaling strength by establish new hydrogen bonds between histidine and pMHC.

### Negative-charged amino acid to histidine mutagenesis

We next investigated the effects of substituting negatively charged residues with histidine on TCR signaling. The TCR55α-E55H mutation was previously shown to increase activation^20^. Introducing this mutation into the TCR55-HLA-B35-HIVpol complex (PDB ID: 6BJ3) ^18^ and analyzing the AlphaFold3-predicted structure revealed potential hydrogen bonds between E55H and Q155 and R151 in HLA-B35 (Figure 2A), as well as a salt bridge with E154 (Figure 2B). Molecular dynamic simulation was previously performed for the interaction between TCR55α-E55H and HLA-B35-HIVpol under shearing force^20^ and suggested catch bonds formation between TCR55α-E55H and B35-Q155, and also between TCR55α-E55H and B35-E154 when the shearing distance is further increasing.

**Figure 2.**
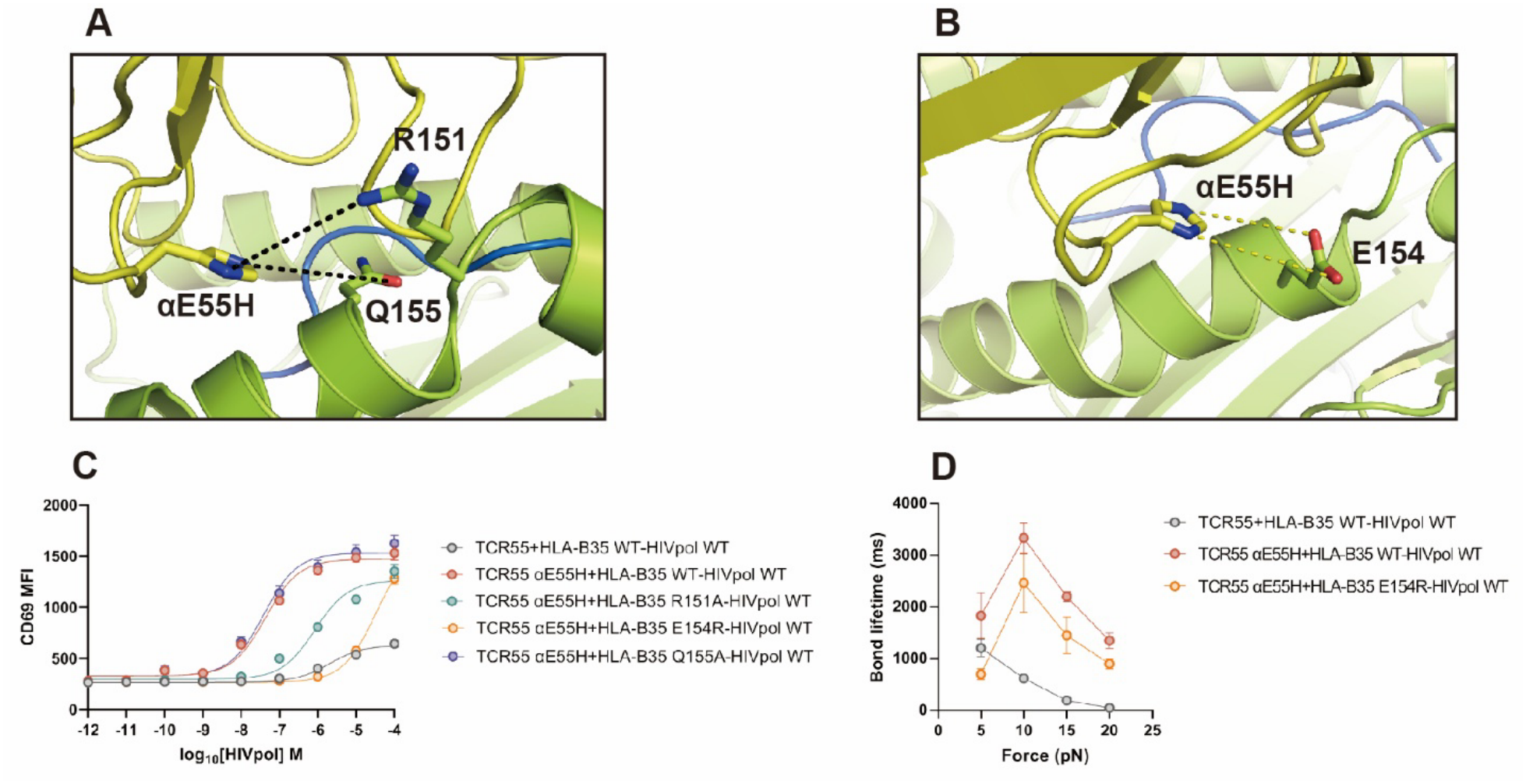
Negative-charged-to-histidine mutagenesis enhances TCR activation and catch-bond formation. (A) AF3-predicted structure of the HLA-B35-HIVpol-TCR55α-E55H complex. The introduced H55 forms hydrogen bonds (black dashed lines) with HLA-B35 residues R151 and Q155. Color coding: TCR (paleyellow), MHC (splitpea), and peptide (marine). (B) AF3-predicted structure showing a salt bridge (yellow dashed line) formed between the TCR55α-H55 side chain and the HLA-B35 residue E154. (C) Activation of TCR-transduced SKW3 cells expressing TCR55α-E55H against HLA-B35 mutants (R151A, E154R, and Q155A) in the context of HIVpol presentation. (D) Catch-bond measurements of TCR55α-E55H interacting with HLA-B35 E154R-HIVpol variants. Bond lifetime is plotted as a function of calibrated force. The peak bond lifetime occurs at 5-20 pN. (C) Data are representative of three experiments. (C-D) Data are shown as means ± SD of technical triplicates

Functional assays with HLA-B35 mutants R151A, E154R, and Q155A showed that E154R markedly reduced TCR activation, R151A caused moderate reduction, and Q155A had no significant effect (Figure 2C). Consistent with this observation, our previous SMD simulation results revealed that the interaction between E55H and Q155 was gradually replaced by the E55H-E154 interaction^20^. Accordingly, catch bond measurement of B35-E154R and TCR55α-E55H showed weaker catch bond signals (Figure 2D). Thus, negative-charged to histidine mutagenesis enhances TCR signaling via formation of new hydrogen bonds and salt bridges.

### Positive-charged amino acid to histidine mutagenesis

We further explored the impact of substituting positively charged residues with histidine. The TAK1 TCRβ-R28H mutation was previously reported to enhance signaling upon binding HLA-A24-WT1^20^. Analysis of the AlphaFold3-predicted TAK1 TCRβ-R28H–HLA-A24-WT1 complex identified potential hydrogen bonding between R28H and K146 in HLA-A24 (Figure 3A), as well as π-π stacking between the aromatic imidazole ring of R28H and W147 in HLA-A24 (Figure 3B).

**Figure 3.**
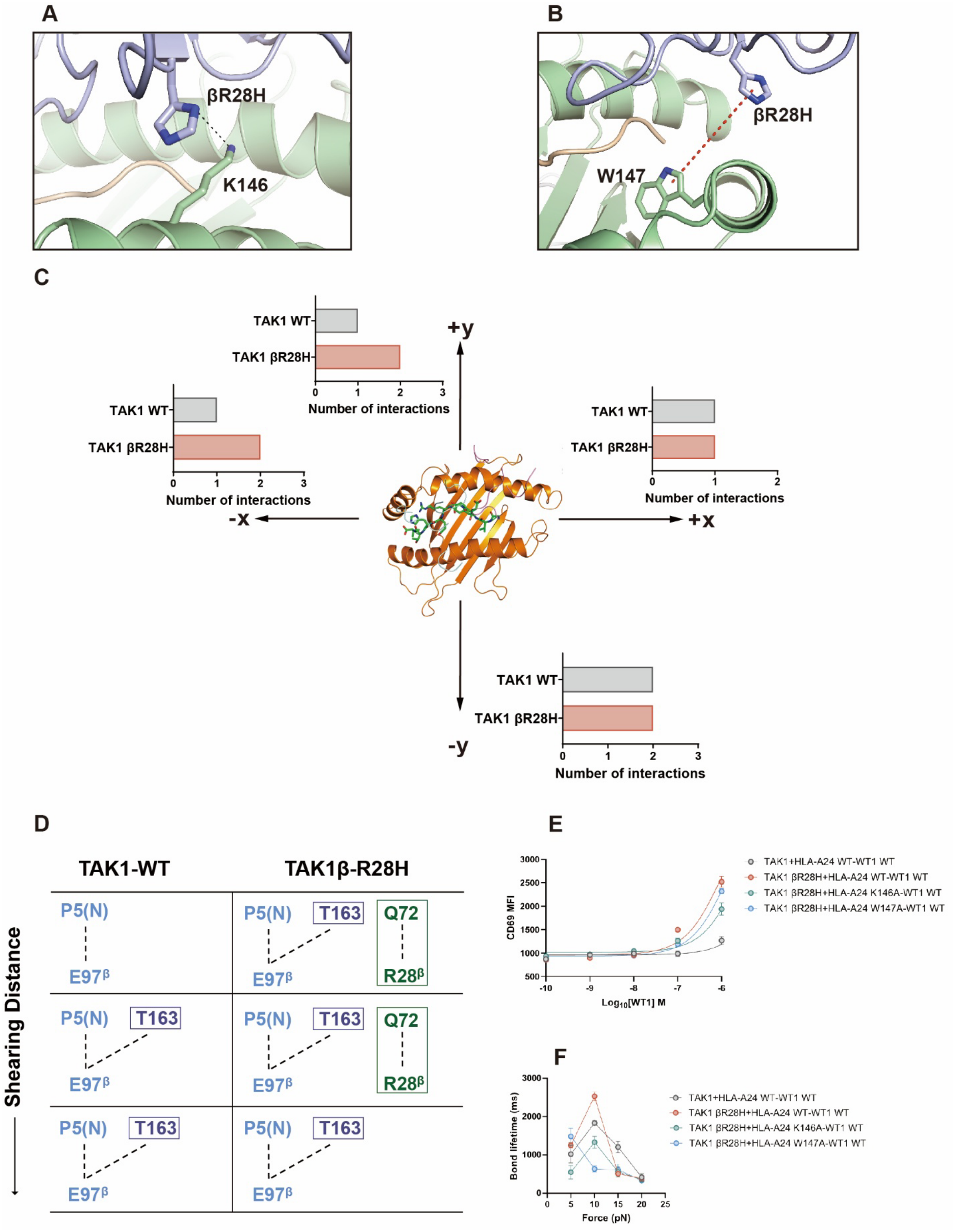
Positive-charged-to-histidine mutagenesis enhances TCR activation and catch-bond formation. (A) AF3-predicted structure of the HLA-A24-WT1-TAK1β-R28H complex. The introduced H28 forms a hydrogen bond (black dashed line) with HLA-A24 residue K146. Color coding: TCR (light blue), MHC (smudge), and peptide (wheat). (B) AF3-predicted structure showing a π-π stacking interaction (red dashed line) formed between the aromatic side chain of β-R28H and HLA-A24 residue W147 (C) Summary of the number of catch bonds (mainly hydrogen bonds and salt bridges) formed by TAK1 variants dissociating from HLA-B35-HIVpol in the ±x and ±y directions. (D) Schematic of the evolution of TAK1 ants and HLA-A24-WT1 interactions under force in the -x direction. Additionally, formed molecular interactions are highlighted within boxes and are displayed in darker colors. Amino acids with superscripts indicate residues of the TCR, those with brackets indicate residues of the peptide, and others are residues of the MHC. (E) Activation of TCR-transduced SKW3 cells expressing TAK1β-R28H against HLA-A24 mutants (K146A and W147A) in the context of WT1 presentation. (F) Catch-bond measurements of TAK1β-R28H interacting with HLA-A24-WT1 variants (K146A and W147A). Bond lifetime is plotted as a function of calibrated force. (E) Data are representative of three experiments. (E-F) Data are shown as means ± SD of technical triplicates

We then performed SMD simulations to examine the dynamic changes in molecular interactions during the disengagement process of TAK1 TCRβ-R28H from HLA-A24-WT1 (Figure 3C and 3D, Figure S1). For shear in the -x and +y directions, TAK1 TCRβ-R28H variants showed more formed interactions compared with TAK1 WT TCR. However, in the +x and -y directions, TAK1 TCRβ-R28H resulted in a comparable number of interactions, consistent with the activation of TAK1 WT TCR (Figure 3C). To get a more detailed understanding of interaction formation, we focused on TAK1 TCRβ-R28H dissociation under shear in the -x direction (Figure 3D, Figure S1). It was found that original interaction β-E97-P5(N) was gradually replaced by the β-E97-T163 interaction in the both systems. When histidine substitutions were introduced into TAK1 TCRβ-R28, this mutation actively participated in the initial formation of interactions during the early stages of shearing, namely the β-R28H-Q72 interaction. But as the shearing distance increased, the R28H-Q72 interaction dissociated, indicating that this interaction likely makes only a minor contribution to catch bond enhancement. Then we tested A24-K146A and A24-W147A mutation and found that A24-K146A mutation significantly reduced the TCR activation level and for A24-W147A, a slight change was observed (Figure 3E). Catch bond measurement also indicated that A24-K146A mutation abrogated catch bond formation with TAK1 TCRβ-R28H. Surprisingly, we found that TAK1 TCRβ-R28H forms slip bonds with A24-W147A (Figure 3F). This finding indicates that the π–π interaction between R28H and W147 has unique features. Distinct from the hydrogen bonds and salt bridges described above, this interaction is required for catch-bond formation, and its loss only leads to a mild reduction in TCR activation. These findings suggest that positive-charged to histidine mutagenesis enhances TCR signaling through hydrogen bonds and π-π interactions.

### Polar amino acid to histidine mutagenesis

We next assessed the effects of polar residue substitution with histidine. The MAGE TCRα-S54H mutation was previously shown to enhance activation by HLA-A1-MAGEA3^20^. Analysis of the AlphaFold3-predicted MAGE TCRα-S54H–HLA-A1-MAGEA3 complex suggested hydrogen bonds between α-S54H and R131, H151, and R157 in HLA-A24 (Figure 4A), as well as a salt bridge with E154 in HLA-B35 (Figure 4B).

**Figure 4.**
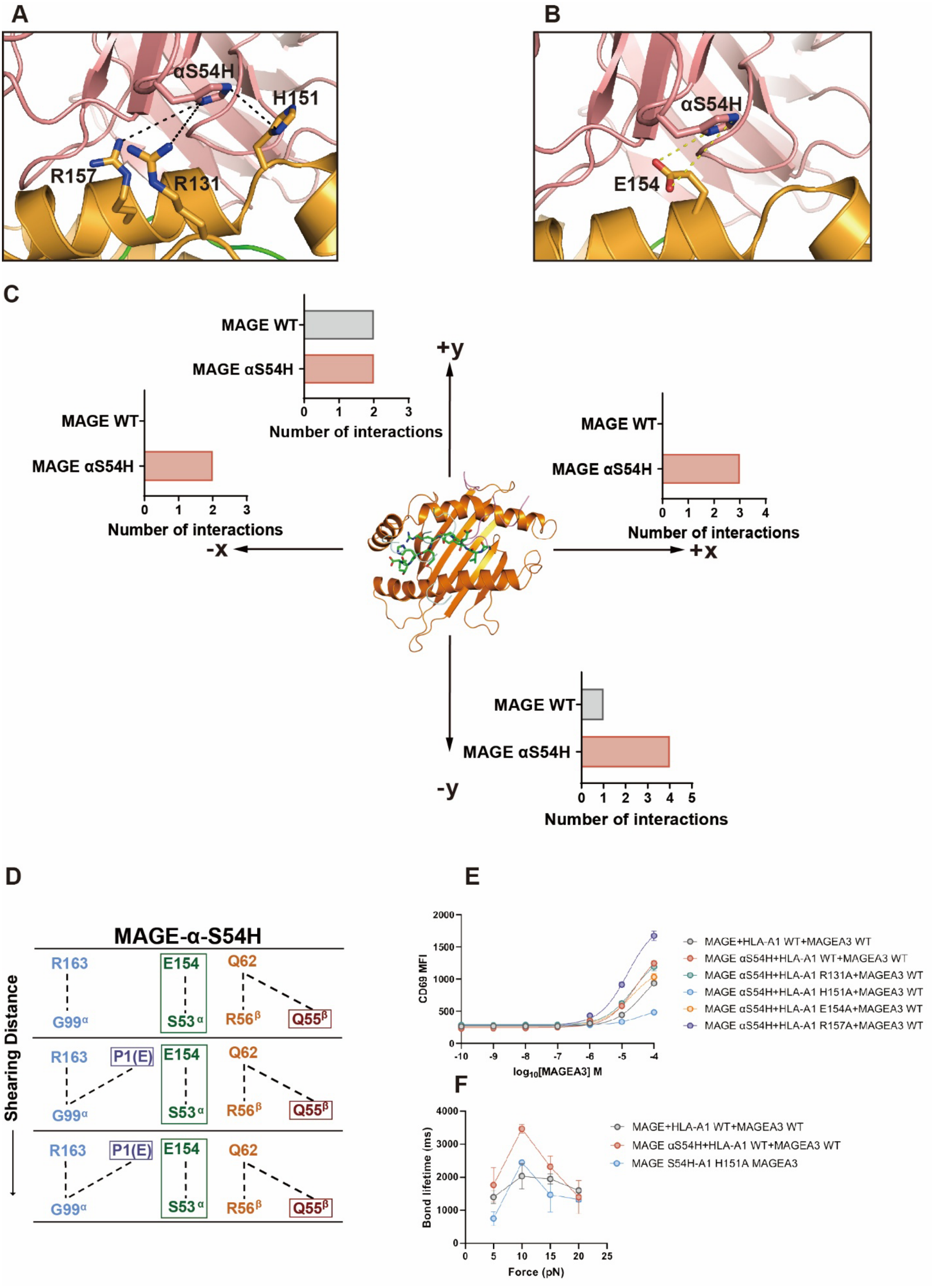
Polar-to-histidine mutagenesis enhances TCR activation and catch-bond formation. (A) AF3-predicted structure of the HLA-A1-MAGEA3-MAGE TCRα-S54H complex. The introduced H54 forms hydrogen bonds (black dashed lines) with HLA-A1 residues R131, H151, and R157. Color coding: TCR (salmon), MHC (bright orange), and peptide (green). (B) AF3-predicted structure showing a salt bridge (yellow dashed line) formed between the MAGE TCRα-H54 side chain and HLA-A1 residue E154. (C) Summary of the number of catch bonds (mainly hydrogen bonds and salt bridges) formed by MAGE TCRα-S54H variants dissociating from HLA-A1-MAGEA3 in the ±x and -y directions. (D) Schematic of the evolution of MAGE TCRα-S54H and HLA-A1-MAGEA3 interactions under force in the -x direction. Formed molecular interactions are highlighted within boxes and are displayed in darker colors. Amino acids with superscripts indicate residues of the TCR, those with brackets indicate residues of the peptide, and others are residues of the MHC. (E) Activation of TCR-transduced SKW3 cells expressing MAGE TCRα-S54H against HLA-A1 mutants (R131A, H151A, E154A, and R157A) in the context of MAGEA3 presentation. (F) Catch-bond measurements of MAGE TCRα-S54H interacting with HLA-A1-MAGEA3 variants. Bond lifetime is plotted as a function of calibrated force. (E) Data are representative of three experiments. (E-F) Data are shown as means ± SD of technical triplicates

We then performed SMD simulations to examine dynamic changes in molecular interactions as MAGE TCRα-S54H dissociates from HLA-A1-MAGEA3 (Figure 4C and 4D, Figure S2). For shear in the ±x and -y directions, MAGE TCRα-S54H variants formed more interactions than MAGE WT TCR. By contrast, MAGE WT TCR formed fewer or no interactions under these shear conditions, consistent with its lack of activation (Figure 4C). Following the same interaction screening procedure described above, we characterized the behavior of MAGE TCRα-S54H dissociation under shear in the -x direction (Figure 4D, Figure S2). We observed the gradual emergence of the α-G99-P1 (E) and β-Q55-Q62 interaction, with the original α-G99-R163 and β-R56-Q62 interaction. In contrast, for MAGE TCRα-S54H variants, α-S53 rather than the hot spot S54H actively existed in the initial formation of interactions during the early stages of shearing, namely the α-S53-E154 interaction and this interaction persisted beyond 20 Å under shear force. This likely arises from the greater steric bulk of the histidine side chain: once serine is mutated to histidine, this substitution may alter the arrangement of the neighboring serine residue S53.

Although catch-bond rearrangement does not occur at the S54H hotspot itself, the HLA residues that interact with this predicted hotspot remain critical within the binding interface. We then tested A1 mutation R131A, H151A E154A and R157A, and found A1-H151A mutation could significantly reduce MAGE TCRα-S54H activation (Figure 4E). A1-H151A also forms lower level of catch bonds with MAGE TCRα-S54H (Figure 4F). Therefore, polar amino acid to histidine mutagenesis could increase TCR signaling strength through hydrogen bond formation.

### Enhanced recognition of tumor antigen via histidine engineering

Histidine-based catch bond engineering not only enhances tumor antigen recognition but also preserves cross-reactivity profiles similar to WT TCRs, thereby limiting off-target toxicity^20^. We investigated the molecular basis of enhanced tumor antigen recognition by the MAGE TCRα-D28H&β-F51H double mutant, which exhibits increased signaling in response to HLA-A1-MAGEA3 without off-target toxicity toward TITIN or other self-peptides. AlphaFold3-predicted structures revealed critical hydrogen bonds between α-D28H and R163, R169 in HLA-A1, and between β-F51H and A1-T73 and H7 of the MAGEA3 peptide (Figure 5A, 5C), as well as a salt bridge between α-D28H and D166 in HLA-A1 (Figure 5B).

**Figure 5.**
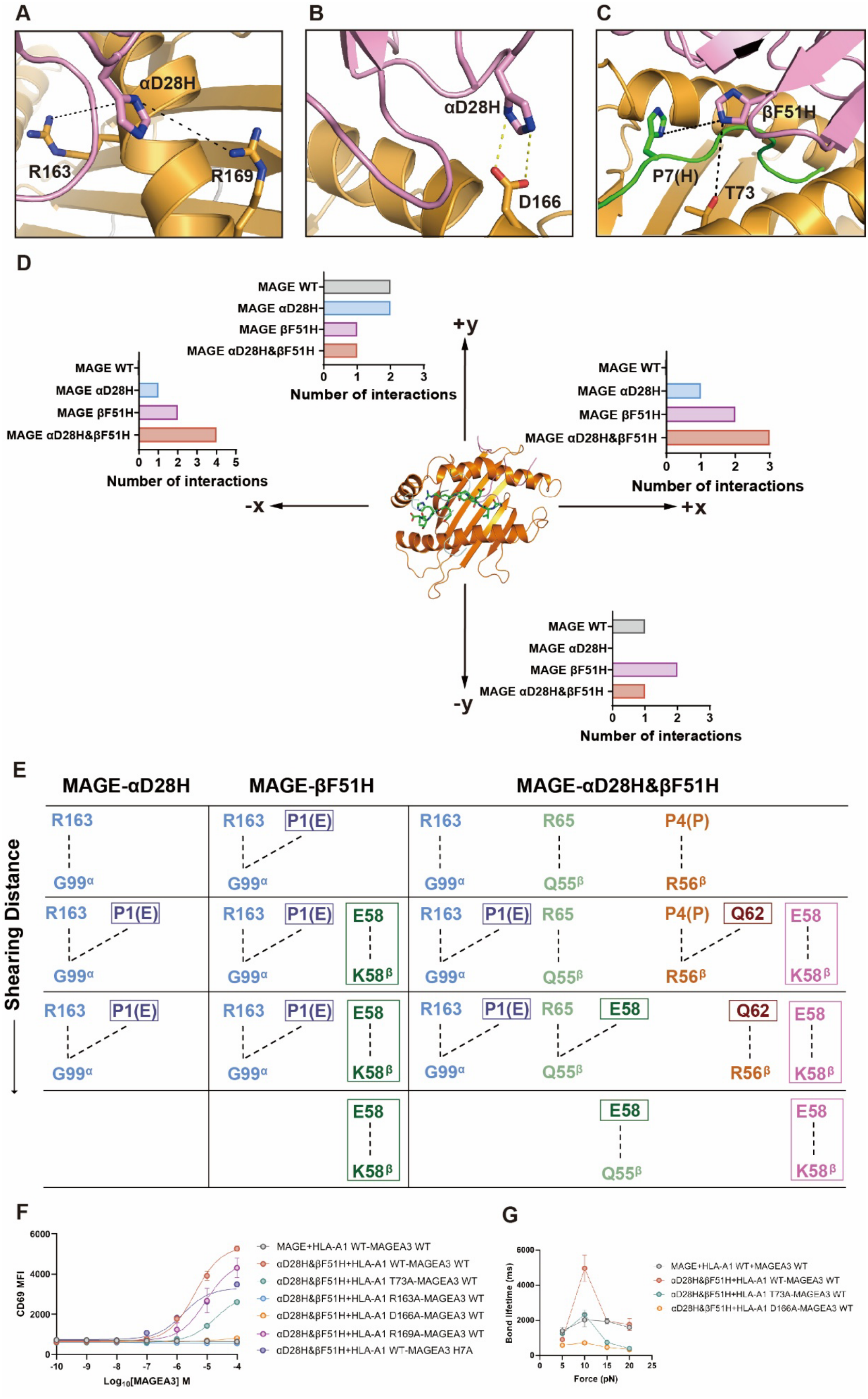
Histidine engineering enhances tumor antigen recognition by increasing catch-bond formation. (A) AF3-predicted structure of the HLA-A1-MAGEA3-MAGE TCRα-D28H&β-F51H complex, highlighting the hydrogen bonds (black dashed lines) formed between the introduced α-H28 and HLA-A1 residues R163 and R169. Color coding: TCR (pink), MHC (bright orange), and peptide (green). (B) AF3-predicted structure showing the salt bridge (yellow dashed line) formed between the MAGE TCRα-H28 side chain and HLA-A1 residue D166. (C) AF3-predicted structure showing the hydrogen bonds (black dashed lines) formed between the introduced β-H51 and HLA-A1 residue T73, as well as the MAGEA3 peptide residue H7. (D) Summary of the number of catch bonds (mainly hydrogen bonds and salt bridges) formed by MAGE TCR variants (WT, α-D28H, β-F51H, and α-D28H&β-F51H) dissociating from HLA-A1-MAGEA3 in the ±x directions. (E) Schematic of the evolution of the MAGE TCRα-D28H&β-F51H and HLA-A1-MAGEA3 interactions under force in the -x direction. Formed molecular interactions are highlighted within boxes and displayed in darker colors. Amino acids with superscripts indicate TCR residues, those with brackets indicate peptide residues, and others are MHC residues. (F) Activation of TCR-transduced SKW3 cells expressing MAGE TCRα-D28H&β-F51H against HLA-A1 mutants (T73A, R163A, D166A, R169A) and the MAGEA3 peptide mutant (H7A). (G) Catch-bond measurements of MAGE TCRα-D28H&β-F51H interacting with HLA-A1-MAGEA3 variants (T73A and D166A). Bond lifetime is plotted as a function of calibrated force. (F) Data are representative of three experiments. (F-G) Data are shown as means ± SD of technical triplicates

We then performed SMD simulations to examine dynamic changes in molecular interactions of MAGE TCRα-D28H/β-F51H/α-D28H&β-F51H dissociates from HLA-A1-MAGEA3 as previously described (Figure 5D and 5E, Figure S3). For shear in the ±x directions, MAGE TCRα-D28H/β-F51H/α-D28H&β-F51H variants showed more formed interactions than MAGE WT TCR (Figure 5D). Following the same interaction screening procedure described above, we characterized the behavior of MAGE TCRα-D28H/β-F51H/α-D28H&β-F51H dissociation under shear in the -x direction (Figure 5E, Figure S3). We found that the α-G99-P1(E) interaction gradually emerged alongside the original α-G99-R163 interaction in all three systems, consistent with the behavior observed for the MAGE TCR α-S54H variant (Figure 5D). This suggests that the formation of the α-G99-P1(E) interaction under shear is a conserved mechanical response for these histidine-substituted variants, regardless of where the histidine substitution is introduced. In the MAGE TCRβ-F51H variant, the β-K58-E58 interaction participated in initial interaction formation at the early stage of shearing, a feature unique to this variant. The MAGE TCRα-D28H&β-F51H double mutant retained the catch-bond pairs identified in the individual single mutants. Additionally, new rearrangement was observed: the original β-Q55-R65 and β-R56-P4(P) interactions were gradually replaced by β-Q55-E58 and β-R56-Q62, respectively. We found that these three hotspot histidine substitutions do not directly contribute to catch bond rearrangement. Instead, they influence neighboring residues. Clear examples include α-S53 in the MAGE TCRα-S54H variant, β-K58 in the MAGE TCRβ F51H variant, and β-K58, β-Q55 and β-R56 in the MAGE TCRα-D28H/β F51H double mutant.

As with the MAGE TCRα-S54H variant, the HLA residues paired with these hotspots are functionally important within the interface. We next tested the HLA A1 mutations T73A, R163A, D166A and R169A, as well as the MAGEA3 peptide mutation H7A. We found that A1-D166A mutation significantly reduced α-D28H&β-F51H TCR activation, while the other mutations produced weaker inhibitory effects (Figure 5E). We measured catch-bond strength between the MAGE TCR α-D28H&β-F51H variant and HLA-A1 T73A- and D166A-MAGEA3. We found both A1-T73A and D166A mutations also formed lower level of catch bonds with α-D28H&β-F51H TCR (Figure 5F).

Therefore, histidine engineering facilitates productive tumor antigen recognition by increasing catch bond formation to support stronger TCR activation, and the key HLA interfacial residues at this interface are required to maintain stable catch bond interactions for this functional response.

### Enhanced antigen recognition by high-affinity maturation

Affinity maturation similarly enhances tumor antigen recognition but may induce off-target toxicity. The affinity-matured A3A TCR, derived from the WT TCR, exhibits improved recognition of HLA-A1-MAGEA3 but cross-reacts with HLA-A1-TITIN^15–17^. We first investigated how the A3A TCR has enhanced recognition of HLA-A1-MAGEA3. The A3A TCR has four mutations in the CDR2α, from IQSS in WT TCR to VRPY (residue 51-54) in A3A TCR. Structural predictions revealed that A3A mutations in CDR2α (IQSS to VRPY) introduce hydrogen bonds between α-S54Y and E161, R157, and between α-Q52R and Q155, H151 in HLA-A1 (Figure 6A), with a putative salt bridge between α-Q52R and E154 (Figure 6B).

**Figure 6.**
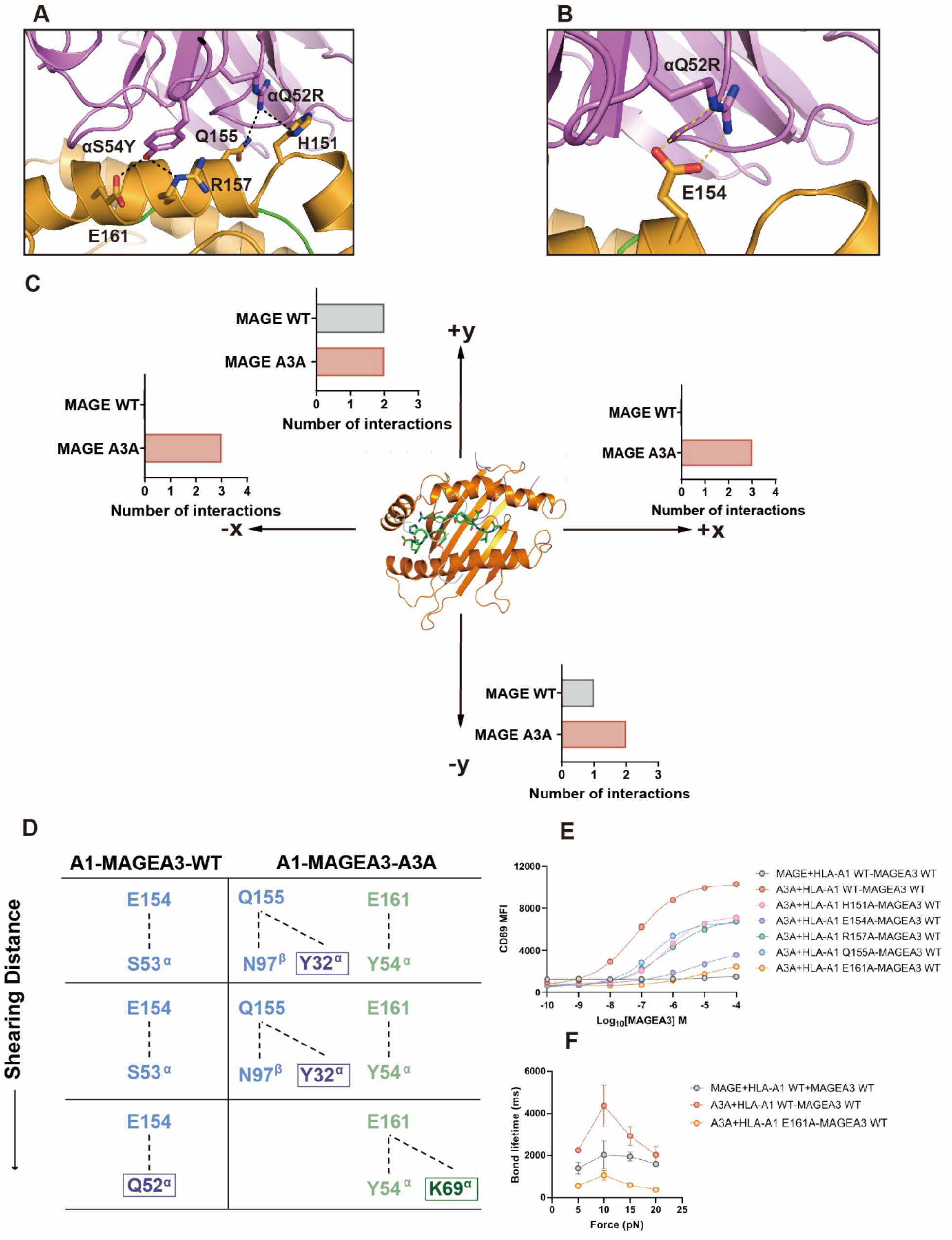
High-affinity maturation enhances antigen recognition through force-dependent catch-bond networks. (A) AF3-predicted structure of the HLA-A1-MAGEA3-A3A TCR complex. The introduced α-Y54 forms hydrogen bonds (black dashed lines) with HLA-A1 residues E161 and R157. Meanwhile, α-R52 forms hydrogen bonds with Q155 and H151. Color coding: TCR (violet), MHC (bright orange), and peptide (green). (B) AF3-predicted structure showing a predicted salt bridge (yellow dashed line) formed between the MAGE TCRα-R52 side chain and HLA-A1 residue E154. (C) Summary of the number of catch bonds formed by MAGE WT TCR and A3A variants dissociating from HLA-A1-MAGEA3 in the ±x and -y directions. (D) Schematic of the evolution of the A3A TCR and HLA-A1-MAGEA3 interactions under force in the -y direction. Formed molecular interactions are highlighted within boxes and displayed in darker colors. Amino acids with superscripts indicate TCR residues, those with brackets indicate peptide residues, and others are MHC residues. (E) Activation of TCR-transduced SKW3 cells expressing A3A TCR against HLA-A1 mutants (H151A, E154A, R157A, Q155A, and E161A) in the context of MAGEA3 presentation. (F) Catch-bond measurements of A3A TCR interacting with HLA-A1 E161A -MAGEA3 variants. Bond lifetime is plotted as a function of calibrated force. (E) Data are representative of three experiments. (E-F) Data are shown as means ± SD of technical triplicates

We then performed SMD simulations to examine dynamic changes in molecular interactions of A3A TCR dissociates from HLA-A1-MAGEA3 as previously described (Figure 6C and 6D, Figure S4). For shear in the ±x and -y directions, A3A TCR variant showed more formed interactions than MAGE WT TCR (Figure 6C). We characterized the behavior of A3A TCR dissociation under shear in the -y direction (Figure 6D, Figure S4). We found that original interaction α-S53-E154 was gradually replaced by the α-Q52-E154 interaction in HLA-A1-MAGEA3-WT TCR systems. In the variant, where residues 51-54 (IQSS) are substituted with VRPY, the catch-bond rearrangement differs from the wild type: the original α-Y54-E161 and β-N97-Q155 interactions are gradually replaced by α-K69-E161 and α-Y32-Q155, respectively.

Notably, only E161 from HLA-A1 participated in catch-bond formation under tension in our SMD simulations. By contrast, the static AF3 structure predicted a broader set of interactions, including H151, E154, R157, Q155 and E161. We then tested H151A, E154A, R157A, Q155A and E161A mutations and found A1-E161A and Q155A mutation significantly reduced A3A TCR activation, while the other mutations produced weaker inhibitory effects (Figure 6E), consistent with SMD simulation results. Since E161A showed the strongest functional effect, we selected this variant for subsequent catch-bond measurement. We found that A1-E161A mutation lowers the catch bond level with A3A TCR (Figure 6F).

Together, these results demonstrate that the enhanced antigen recognition of the affinity matured A3A TCR is supported by force dependent catch bond networks at the TCR-HLA interface.

### Off-target toxicity by high-affinity maturation

We next examined the molecular basis for A3A TCR recognition of the off-target HLA-A1-TITIN complex. Structural predictions revealed that despite the different peptide, the overall interaction mode resembled that of the MAGEA3 complex, with no direct peptide interactions detected (Figure 7A, 7B).

**Figure 7.**
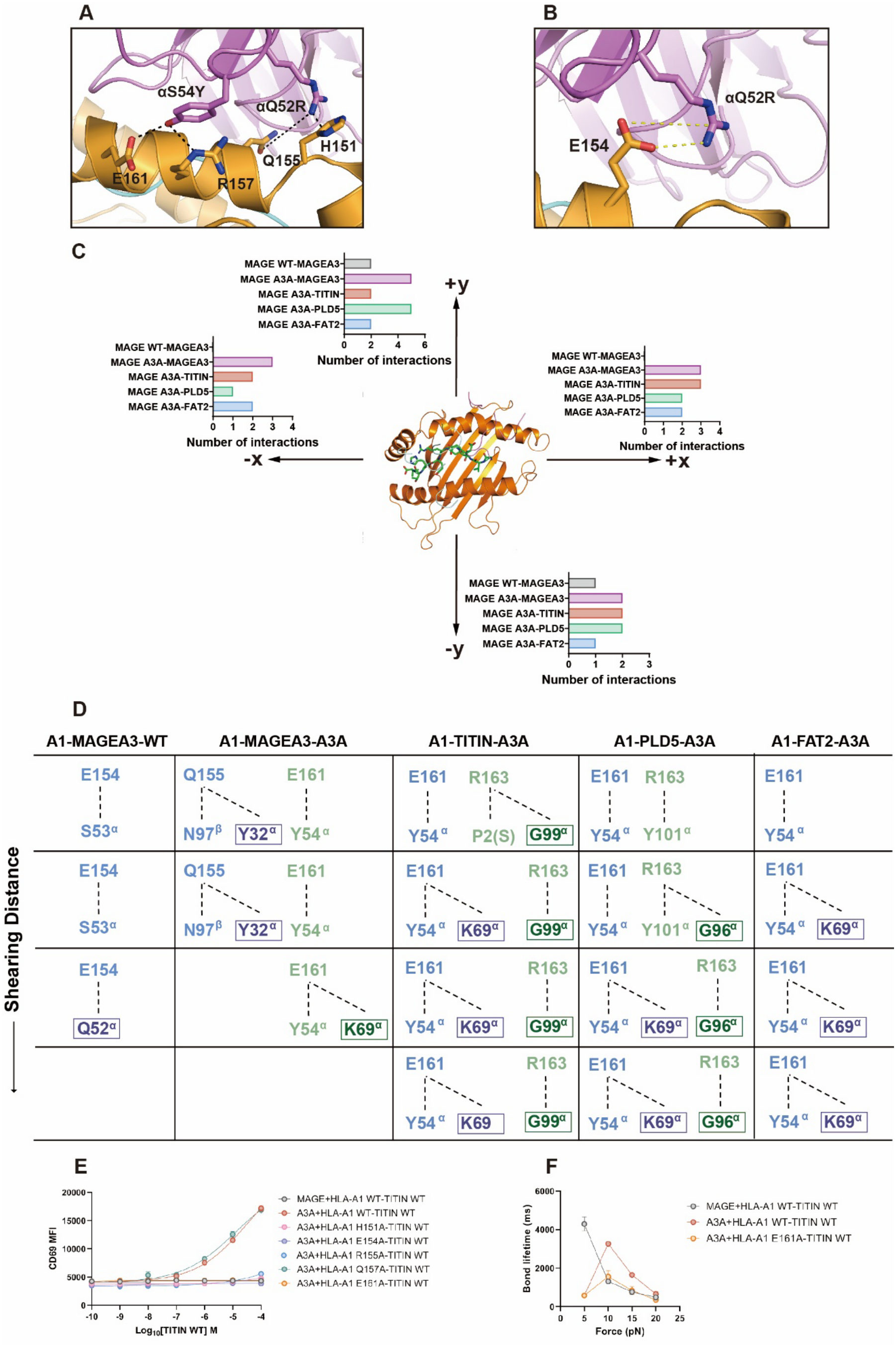
Off-target toxicity of high-affinity maturation is driven by conserved catch-bond networks and distinct force-induced rearrangements. (A) AF3-predicted structure of the HLA-A1-TITIN-A3A TCR complex. The introduced α-Y54 forms hydrogen bonds (black dashed lines) with HLA-A1 residues E161 and R157. Meanwhile, α-R52 forms hydrogen bonds with Q155 and H151. Color coding: TCR (violet), MHC (bright orange), and peptide (cyan). (B) AF3-predicted structure showing a predicted salt bridge (yellow dashed line) formed between the MAGE TCRα-R52 side chain and HLA-A1 residue E154. (C) Summary of the number of catch bonds formed by A3A TCR dissociating from HLA-A1 presenting target (MAGEA3) and off-target peptides (TITIN, PLD5, and FAT2) in the ±x and ±y directions. (D) Schematic of the evolution of A3A TCR and HLA-A1-off-target peptide interactions under force in the -y direction. Formed molecular interactions are highlighted within boxes and displayed in darker colors. Amino acids with superscripts indicate TCR residues, those with brackets indicate peptide residues, and others are MHC residues. (E) Activation of TCR-transduced SKW3 cells expressing A3A TCR against HLA-A1 mutants (H151A, E154A, R157A, Q155A, and E161A) in the context of TITIN presentation (F) Catch-bond measurements of A3A TCR interacting with HLA-A1 E161A -TITIN variants. Bond lifetime is plotted as a function of calibrated force. (E) Data are representative of three experiments. (E-F) Data are shown as means ± SD of technical triplicates

We then performed SMD simulations to examine dynamic changes in molecular interactions of A3A TCR dissociates from HLA-A1-TITIN/PLD5/FAT2 as previously described (Figure 7C and 7D, Figure S5). Under shear along the ±x and ±y directions, A3A TCR bound to HLA A1-MAGEA3 or HLA A1-TITIN formed more interactions than WT TCR (Figure 7C). In comparison, the complexes presenting the off-target peptides PLD5 and FAT2 had fewer catch-bond interactions overall, with values comparable to MAGE WT TCR only in a small subset of shear directions. Following the same interaction screening procedure described above, we characterized the behavior of A3A TCR dissociation from HLA-A1-TITIN/PLD5/FAT2 under shear in the -y direction (Figure 7D, Figure S5). As noted earlier, this complex exhibits a distinct catch bond rearrangement pathway: the initial α Y54-E161 and β N97-Q155 interactions are gradually replaced by α K69-E161 and α Y32-Q155, respectively. This α Y54-E161 contact is conserved across all off target complexes. Two distinct catch bond rearrangement patterns were observed: one is the transition from P2(S)-R163 to α G99-R163 in the complex bearing the TITIN epitope, and the other is the transition from α Y101-R163 to α G96-R163 in the complexes bearing PLD5 epitope. This is probably because residue 2 is valine in MAGEA3, serine in TITIN, and threonine in PLD5 and FAT2. The V2 to S2 change modulates steric packing and reshapes initial contacts with HLA A1-R163 to drive the rearrangement seen for TITIN. Notably, PLD5 and FAT2 share similar threonine side chain and weak conformational restriction at position 2, but only PLD5 exhibits the α Y101-R163 to α G96-R163 transition.

Following the same strategy described above, we then tested the same set of HLA A1 mutations applied to the HLA A1-MAGEA3-A3A TCR complex in the HLA-A1–TITIN-A3A TCR complex, and found that A1-E161A mutation significantly reduced activation of A3A TCR, whereas the other mutations exerted weaker inhibitory effects, consistent with the observations for the HLA A1-MAGEA3-A3A TCR complex. (Figure 7E). Moreover, A1-E161A mutation decreased catch bond level with A3A TCR (Figure 7F). The same mutation site impairs TCR activation in both the HLA A1-MAGEA3-A3A TCR and HLA A1-TITIN-A3A TCR complexes, indicating that A3A TCR relies on a similar interfacial contact network to engage HLA A1 loaded with either MAGEA3 or TITIN.

Collectively, these results reveal that the affinity-matured A3A TCR can recognize the off-target TITIN epitope via a conserved catch bond network centered on HLA A1, while distinct catch bond rearrangement patterns are triggered by different off target epitopes.

### Mechanism of specificity and off-target toxicity

To further investigate the off-target mechanism of the A3A TCR variant, we compared the cross-reactivity profiles of the A3A TCR, α-D28H, β-F51H, α-D28H&β-F51H mutants, and the WT against a set of 12 A3A-agonist peptides^24^ (Figure 8A and 8B, Figure S6 A-C). Consistent with previous reports, the A3A TCR variant exhibited a highly cross-reactivity profile. It was strongly activated by off-target peptides (TITIN, PLD5, and FAT2) and was weakly activated by other agonist peptides. In contrast, the WT and the His-engineered variants (α-D28H, β-F51H, and the double mutant α-D28H/β-F51H) showed weak or no responses across this antigen panel. Notably, only high concentrations of PLD5 slightly activated the β-F51H single mutant and the α-D28H/β-F51H double mutant. MAGEA6, a cancer/testis antigen highly homologous to MAGEA3, was included as a disease-relevant positive reference; its activation by all MAGE TCR variants confirmed that the observed functional differences were not due to impaired receptor expression or folding.

**Figure 8.**
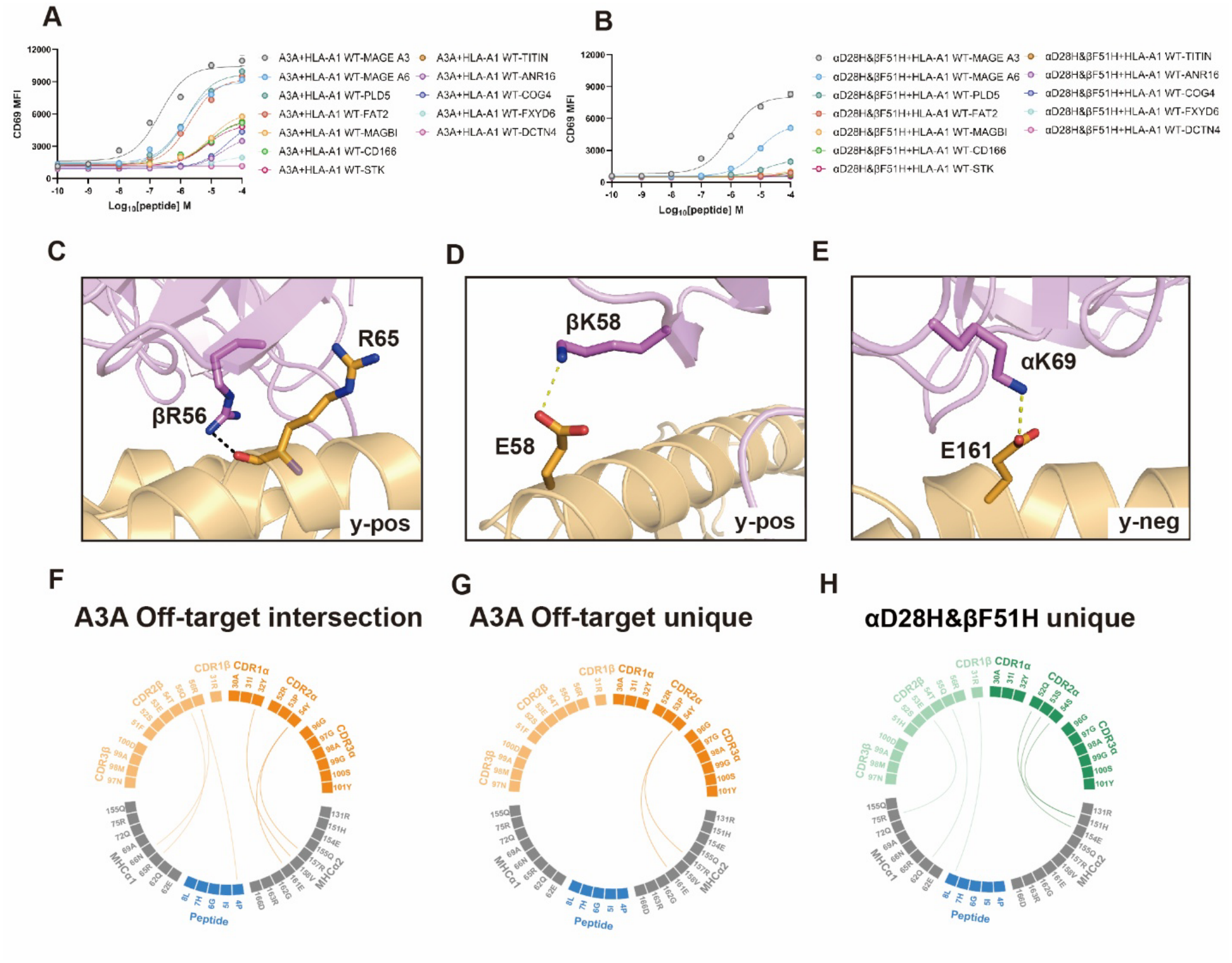
Distinct force-bearing mechanisms drive the cross-reactivity of A3A and the specificity of the His-engineered TCR. (A) Activation of TCR-transduced SKW3 cells expressing A3A TCR against a panel of 12 A3A-agonist peptides. (B) Activation of TCR-transduced SKW3 cells expressing the His-engineered MAGE TCRα-D28H&β-F51H against the same 12-peptide panel. (C) SMD structural snapshot of the A3A complex, highlighting the newly formed non-specific HLA backbone contact β-K58-E58 (hydrogen bond) under shear. (D) SMD structural snapshot showing the formation of the β-R56-R65 contact (y+ direction, hydrogen bond) in the A3A complex. (E) SMD structural snapshot highlighting the key non-specific electrostatic lock α-K69-E161 (salt bridge, y-direction) that bypasses peptide recognition. (F) Chord diagram showing the intersection (common) interactions across all A3A complexes (MAGEA3 and off-target peptides). (G) Chord diagram showing the interactions unique to A3A TCR complexes (MAGEA3 and off-target peptides). (H) Chord diagram showing the interactions unique to the MAGE TCRα-D28H&β-F51H variant. (A-B) Data are representative of three experiments. Data are shown as means ± SD of technical triplicates

To understand the structural basis for the distinct cross-reactivity profiles, we next analyzed the mechanical responses of these TCRs using the SMD simulations. We focused our mechanistic comparison on the double mutant and the highly cross-reactive A3A variant (complexed with both target and off-target peptides). The simulations revealed clear differences in how these variants respond to mechanical load (Table S1 and S2). The MAGE WT TCR showed mechanical fragility. Compared to the other variants, it formed fewer new interactions during SMD stretching. In contrast, the A3A TCR variant showed strong mechanical adaptation, but lost peptide specificity. When pulled, A3A slid along the interface and formed non-specific contacts with the HLA backbone, such as β-K58-E58 and β-R56-R65 (Figure 8C and 8D, Table S1 and S2). More importantly, under y-neg loading, a persistent non-specific electrostatic lock, α-K69-E161, was consistently formed in all A3A systems (MAGEA3 and off-target peptides) (Figure 8E, Table S1 and S2). This generic anchor bypassed peptide recognition and locked the TCR onto the HLA backbone, providing a molecular explanation for the severe off-target effects of A3A. In contrast, the double mutant variant largely avoided these fixed anchors; its only overlapping non-specific contact with A3A was β-R56-Q62.

In the TITIN system, the A3A variant formed catch-bond-transient interactions highly resembling those in the MAGEA3 system, indicating a shared mechanical pathway. In contrast, its mechanical response in the PLD5 and FAT2 systems was less constrained. Furthermore, we found that the interactions with MAGEA3 and off-target peptides were mediated through different regions, primarily involving the opposite CDR2β or adjacent CDR3α, which contrasts with the interaction pattern of the α-D28H/β-F51H variant. This shifted binding pattern likely results from steric constraints. Consistent with previous findings^24^, the bulky aromatic (Y) and rigid (P) residues introduced by the VRPY mutation in CDR2α can cause local structural clashes under force, forcing the mechanical load to be redistributed to adjacent loops. In contrast, the α-D28H/β-F51H variant maintained a more focused interaction pattern, avoiding this stress-induced shift.

We next analyzed the initial static interaction networks of these TCR-pMHC complexes to understand the ground-state basis for their distinct mechanical fates (Table S3 and S4). Although the overall contact statistics across the six CDR loops showed no extreme differences among the variants (Figure S7), a detailed analysis of the specific static interactions revealed distinct binding modes. By comparing the specific interfacial interactions (Figure 8F-H, Figure S8), we found distinct shared and unique binding patterns. Across all A3A off-target complexes, a common feature was the loss of peptide contacts; the TCR mainly bound to the HLA backbone (Figure 8F). The interactions unique to these complexes primarily involved the substituted Y54 in CDR2α, which formed hydrogen bonds and electrostatic interactions with the conserved MHCα2 helix (e.g., E154, R157, and E161) (Figure 8G). This static binding is consistent with our SMD data, where the α-K69-E161 bond formed most frequently in all off-target groups. Ultimately, this strong binding to the HLA backbone allows A3A to tolerate different off-target peptides regardless of their sequence. In contrast, the interactions unique to the α-D28H/β-F51H variant were highly focused on the peptide, specifically at the L8 residue of MAGEA3 (Figure 8H). Its CDR3 loops tightly bound these peptide residues, showing high specificity.

In summary, the bulky VRPY mutation in A3A TCR alters the initial binding, shifting the interaction focus from the peptide to the HLA backbone. Under mechanical load, this shift drives A3A to form non-specific anchors, allowing it to survive on divergent off-target peptides. Conversely, the α-D28H/β-F51H variant avoids this structural shift and strictly relies on precise CDR3-peptide contacts, maintaining high specificity regardless of the applied force.

### Prediction of histidine-engineering hotspots

Given that histidine scanning typically involves mutagenesis of numerous CDR residues, we evaluated whether molecular dynamics simulations could predict histidine-engineering hotspots computationally. Using the HLA-A2-NYESO1-specific 1G4 TCR as a model, experimental histidine scanning identified ten hotspot residues (six in the α chain and four in the β chain) where single histidine substitutions enhanced activation (Figure 9A and 9B, Figure S9 A-G). At the same time, we performed SMD simulations to examine the dynamic changes in molecular interactions during the disengagement process of 1G4 TCR from HLA A2-NYESO1. We computed average interaction volumes for four directions and ranked residues to obtain the top 10 candidates for each chain (Figure 9C and 9D). Hence, for the TCR α chain, the MD simulation recovered 66.6% of the histidine engineering hotspots (Figure 9E), while for the TCR β chain, the MD simulation surprisingly recovered 100% of these hotspots (Figure 9F). These results demonstrate that SMD simulations can effectively predict histidine-engineering hotspots, reducing experimental burden and facilitating rational TCR design with improved specificity and reduced off-target toxicity.

**Figure 9.**
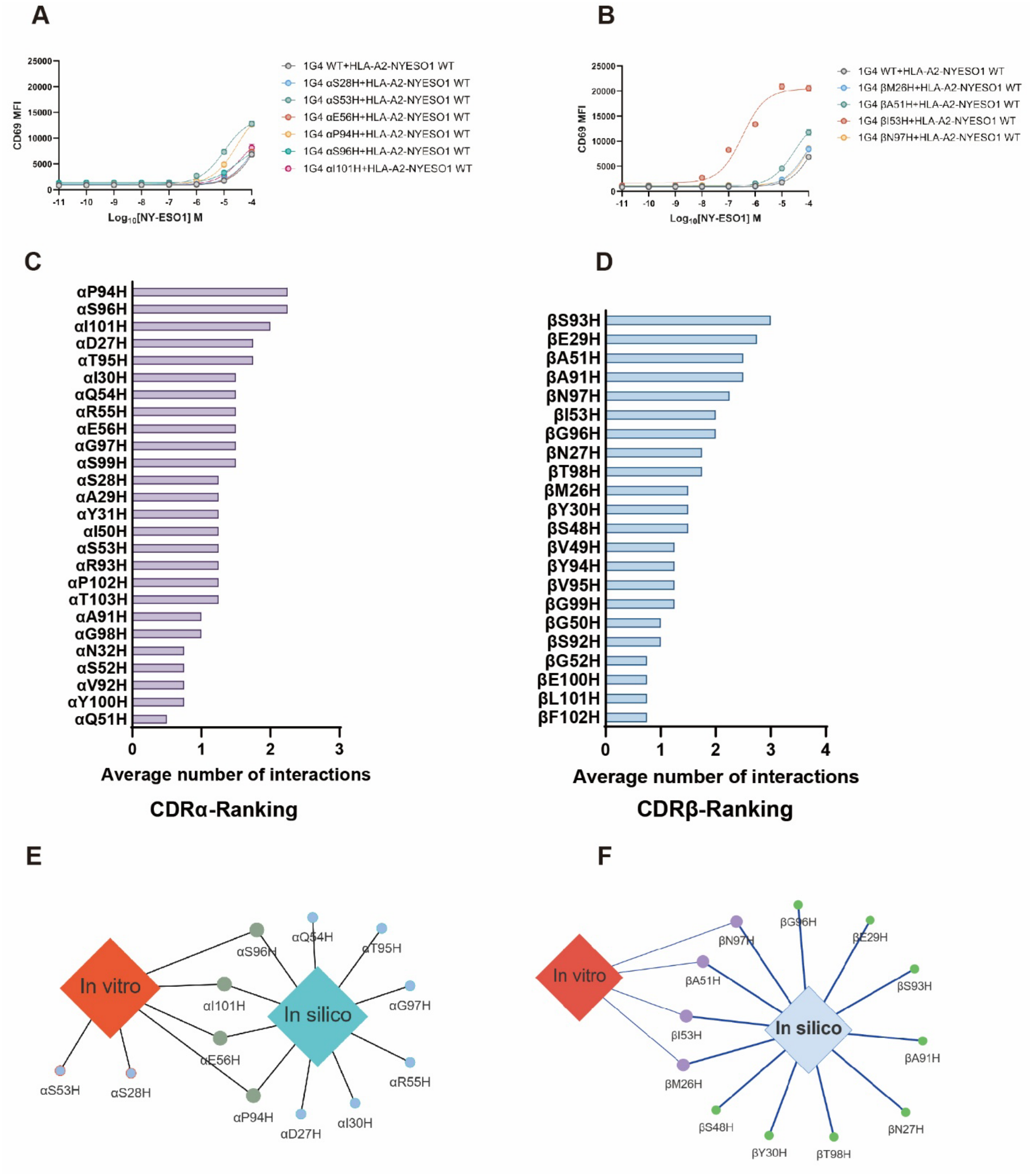
SMD simulations effectively predict histidine-engineering hotspots in the 1G4 TCR. (A) Hotspots of the 1G4 TCR α chain for tuning TCR signaling strength. Selected single histidine-modified 1G4 variant-transduced SKW3 cells were activated by titrated HLA-A2-NYESO1 peptide and analyzed by upregulation of CD69 (6 hotspots identified). (B) Hotspots of the 1G4 TCR β chain for tuning TCR signaling strength. Selected single histidine-modified 1G4 variant-transduced SKW3 cells were activated by titrated HLA-A2-NYESO1 peptide and analyzed by upregulation of CD69 (4 hotspots identified). (C) Ranking of the top 10 candidate hotspot residues for the TCR α chain based on SMD-computed interaction volumes. (D) Ranking of the top 10 candidate hotspot residues for the TCR β chain based on SMD-computed interaction volumes. (E) Venn diagram comparing the SMD-predicted candidate residues with the experimental hits for the TCR α chain, showing a recovery rate of 66.6% (4 out of 6 experimental hotspots were predicted). (F) Venn diagram comparing the SMD-predicted candidate residues with the experimental hits for the TCR β chain, showing a recovery rate of 100% (4 out of 4 experimental hotspots were predicted). (A-B) Data are representative of three experiments. Data are shown as means ± SD of technical triplicates

## Discussion

The development of TCRs with enhanced signaling strength remains critical, particularly for targeting self-peptide antigens in solid tumors. While affinity maturation has been instrumental in TCR engineering and underpins the first FDA-approved TCR-TCE and TCR-T therapies, increased affinity does not invariably translate to improved signaling efficacy and may induce severe off-target toxicities. Emerging evidence supports the concept of TCRs as mechanosensors that form catch bonds with pMHC under shear forces (∼10 pN), prolonging interaction lifetimes and enhancing signaling. Histidine scanning has emerged as a universal strategy to mechano-sensitize TCRs, augmenting catch bond formation and signaling without eliciting off-target toxicity. However, the biochemical basis by which histidine substitutions enhance TCR activation at specific residues has remained elusive.

Histidine scanning has been previously employed in protein engineering to modulate pH-sensitive protein-protein interactions^25–31^. In mechanosensory receptors such as TCRs and Notch, histidine substitutions at defined hotspots enhance catch bond formation and receptor triggering. Notably, the native residues at these hotspots vary widely in chemical properties, including hydrophobic, negatively charged, positively charged, and polar amino acids. The unique chemical features of histidine—its positive charge, intermediate side chain length, imidazole ring, and hydrogen bonding capacity—enable it to form novel interactions with pMHC.

Our study elucidates how histidine substitutions reprogram TCR mechano-sensitivity. We demonstrate that mutating residues of diverse chemical classes to histidine enhances TCR signaling by establishing new specific interactions (hydrogen bonds, salt bridges, π-π stacking), converting slip bonds into catch bonds. This engineering strategy strengthens tumor antigen recognition while preserving high specificity. In contrast, affinity maturation (e.g., A3A) also enhances catch bond formation but induces off-target toxicity by shifting mechanical load from the peptide to the HLA backbone, forming non-specific anchors such as α-K69-E161. Histidine-engineered TCRs avoid this shift, relying on precise peptide contacts. Furthermore, we show that SMD simulations can predict histidine-engineering hotspots, guiding rational TCR design.

Despite the chemical versatility of histidine and its capacity to substitute various residues to enhance catch bonds, histidine scanning remains experimentally laborious, typically requiring several weeks for cloning, lentiviral packaging, cell line establishment, and activation assays. While fully AI-driven histidine engineering is currently limited by insufficient activation data, molecular dynamics simulations offer a promising in silico approach for hotspot prediction. Using the 1G4 TCR model, we demonstrated that simulations can recover a substantial proportion of histidine-engineering hotspots. Future work should focus on improving predictive accuracy to streamline TCR engineering efforts.

## Experimental procedures

### Cell lines

The SKW3 cell line was obtained from DSMZ. The K562 and 293T cell lines were purchased from the American Type Culture Collection (ATCC). The LentiX cell line was obtained from TaKaRa. Expi293F cells were purchased from Thermo Fisher Scientific.

SKW3 and K562 cells were cultured in complete RPMI 1640 medium (Gibco, Cat# C11875500BT) supplemented with 10% fetal bovine serum (FBS; Excell, Cat# FSD500) and penicillin/streptomycin (BBI, Cat# E607011-0100). 293T and LentiX cells were maintained in complete DMEM (Gibco, Cat# C11995500BT) supplemented with 10% FBS and penicillin/streptomycin. Expi293F cells were cultured in 293F Hi-Expression Medium (OPM Biosciences, Cat# AC601501).

### Structural prediction

AlphaFold3 (https://alphafoldserver.com/) was used for the structure prediction of HLA-A1-MAGEA3/TITIN-MAGE TCR, HLA-B35-HIVpol-TCR55 and HLA-A24-WT1-TAK1 TCR mutations^32^. Inputs included TCR α/β chains, peptide and MHC sequences. The top models were analyzed for interface residues using PyMOL.

### Molecular dynamic simulation

Five TCR-antigen-MHC systems were investigated in this study: HLA-A24-WT1-TAK1 TCR, HLA-A1-MAGEA3-WT TCR, HLA-A1-MAGEA3/off-target antigen-TCR A3A, HLA-A1-MAGEA3-TCRα-D28H/β-F51H/α-D28H&β-F51H, and 1G4/NYESO1/HLA-A2. For the first three systems, wild-type complexes comprising the TCR Vα and Vβ domains, the HLA α1 and α2 domains, and the antigen peptide were modeled using AlphaFold3^32^. The HLA-A2-NYESO1-1G4 TCR complex was constructed using the corresponding coordinates from the crystal structure deposited under PDB ID 2BNQ^33^. Mutant complexes were generated by replacing the target residue with histidine.

Before simulation, all complexes were oriented such that the N-to-C-terminal axis of the antigen peptide aligned with the +x direction. Molecular dynamics (MD) simulations were then performed to resolve steric clashes, relax unfavorable interactions, and refine the starting structures. All simulations used the AMBER 24 software package (University of California, San Francisco, USA) and the ff14SB force field^34^.

Each oriented complex was solvated in a rectangular TIP3P water box with a minimum distance of 10.0 Å between the solute and the box boundaries, and Na⁺ and Cl⁻ ions were added to neutralize the system. Following three rounds of energy minimization with positional restraints, each system was gradually heated to 300 K over 100 ps and equilibrated for 10 ns in the NVT ensemble and a further 10 ns in the NPT ensemble. Relaxation MD simulations were subsequently performed at 300 K and 1.0 atm. During this relaxation phase, bonds involving hydrogen atoms were constrained using SHAKE^35^, permitting a 2 fs integration time step. Short-range nonbonded interactions were evaluated using a 10.0 Å cutoff, whereas long-range electrostatic interactions were calculated using the particle mesh Ewald (PME) method^36^. Temperature and pressure were maintained using a Langevin thermostat and a Berendsen barostat, respectively.

During relaxation, a constant external force of 13.9 pN was applied to the TCR Vαβ along the +x direction, following the protocol of Wang et al.^20^. This force falls within the approximately 10–15 pN range associated with peak catch-bond lifetimes in several reported TCR–pMHC systems. Under these conditions, the complexes remained associated without substantial displacement along the +x direction. A cumulative 1500 ns of relaxation MD simulations was performed for each system. All simulations were conducted on a Linux-based high-performance computing cluster.

Relaxed structures were used as starting configurations for shearing simulations. Each complex was re-solvated in a cubic TIP3P water box with a side length of 120.0 Å, providing sufficient space for pulling in all directions. The resulting systems contained approximately 150,000 atoms. Shearing was performed using constant-velocity steered molecular dynamics (SMD)^37^, with the center of mass of the TCR Vαβ pulled relative to the MHC along the +x, −x, +y, or −y direction. Specifically, the TCR Vαβ center of mass was coupled through a harmonic spring with a force constant of 2.0 kcal mol⁻¹ Å⁻² to a reference point moving at 20 Å ns⁻¹ along the selected direction. Each simulation lasted 2.5 ns, yielding a total reference-point displacement of 50 Å.

Hydrogen bonds and salt bridges were analyzed using the CPPTRAJ module^38^ of AMBER 24. Hydrogen bonds were defined by a donor–acceptor distance of less than 3.2 Å and a donor–hydrogen–acceptor angle greater than 150°. Salt bridges were defined by a distance of less than 3.2 Å between oppositely charged residues.

### Establishment of T cell lines and antigen-presenting cell lines

6x10^5^ Lenti-X cells were seeded in a 6-well plate with 2 mL complete DMEM medium. Next day, 750 ng pHR-TCR, 500 ng psPAX (Addgene, Cat# 12260), and 250 ng pMD2G (Addgene, Cat# 12259) were mixed with 1.5 μL polyethylenimine (PEI 1 mg/mL, Kyfora Bio, Cat# 24765-100) and 100 μL Opti-MEM (Gibco, Cat# 31985070). The mixture was vortexed and rested at room temperature for 20 min. The supernatant of Lenti-X cell culture was replaced with 2 mL fresh complete RPMI medium. The DNA/PEI/Opti-MEM mixture was added into the Lenti-X culture dropwise. The Lenti-X cells were cocultured at 37℃, 5% CO_2_ for 48 hours. The lentivirus supernatant was collected and filtered through a 0.45 μm strainer to remove cell debris. 4 mL lentivirus supernatant was added into 10^6^ SKW3 T or K562 cells and cultured at 37℃, 5% CO2 for 48 hours. The expression of TCR was detected by anti-TCR staining and analyzed by flow cytometry (Thermo Fisher Attune), and the expression of HLA-A*01:01 was detected by detecting GFP fluorescence and analyzed by flow cytometry (Thermo Fisher Attune).

### TCR activation assay

Antigen-presenting cells (APCs) used in this paper were 293T-HLA-A*01:01-GFP or K562. APCs were pulsed with titrated peptides (Genscript) and cultured at 37℃, 5% CO_2_ for 3 hours. APCs were washed with cRPMI once to remove excess peptides. For CD69 measurement, 10^5^ APCs were cocultured with 10^5^ TCR-SKW3 T cells at 37 ℃, 5% CO_2_ for 14 hours. Cells were stained with anti-CD69 (Biolegend, Cat# 310910) and analyzed by flow cytometry.

### Histidine scanning mutagenesis of TCR

The CDRs of each TCR were predicted by IMGT (imgt.org). Each residue of CDRs, except those which were originally histidine, was mutated into histidine at one time. Specifically, primers (Sangon) were designed to clone single-residue-mutated fragments. Fragments were purified through agarose gel electrophoresis and then cloned into pHR vector (Addgene, Cat# 79121).

### Protein production of TCR and pMHC (Expi293F)

The HLA-A1, HLA-B35 and their mutants (ECD) were cloned as single-chain trimer [peptide-(G_4_S)_3_-β2m-(G_4_S)_4_-MHC ECD] into pD649 backbone, respectively. Expi293F cells were cultured in HEK293F serum free medium-II at 37°C under 5% CO_2_ with agitation at 120 r.p.m. Transfection was performed when the cell density reached 2 × 10 cells/mL, 20 mL Opti-MEM, 400 μg plasmids, and 1.2 mL PEI (1 μg/μL) were thoroughly mixed and incubated at room temperature for 20 min. The mixture was then added to 400 mL of Expi293F cell culture containing 800 million cells. At 24h post-infection, 1000× enhancer 1 (200 mM valproic acid stock, Sparkjade, Cat# SJ-MN0055-500 mg) and 200× enhancer 2 (1.4 M sodium propionate stock, Adamas, Cat# 01592575) were added into the Expi293F cell culture. Transfected cells were cultured for another 72 h before they were collected. The cell culture supernatant was collected, and cell pellets were removed by centrifugation at 2000 g for 10 min at 4℃. To the supernatant of pMHC, 10 mL Ni-NTA was added, followed by incubation at 4 ℃ overnight. On the next day, the mixture was passed through the column by gravity. The Ni-NTA resin was washed with 15 column volumes (CV) of HBS buffer (20 mM HEPES pH 7.2, 150 mM NaCl) containing 10 mM imidazole (Sangon, Cat# A600277-0500).

Subsequently, the target protein was eluted with 6 CV of HBS buffer containing 300 mM imidazole. The eluted protein was concentrated and buffer-exchanged into HBS buffer using an Amicon concentrator. The protein concentration was finally measured on a Nanodrop. Then, the protein was concentrated and further purified by gel filtration using a Superose 200 10/300GL size exclusion column (Cytiva) with a running buffer containing 20 mM HEPES pH 7.5, and 150 mM NaCl. Subsequently, the peak fractions were collected and concentrated for further use.

### Expression of pMHC (inclusion body)

The HLA-A24 and its mutants (ECD) or β-2-microglobulin were cloned into pET28a (Addgene, Cat# 69864-3), respectively. Rosetta (DE3) competent cells (WEIDI, Cat# EC1014S) were transformed with pET28a-MHC or pET28a-β2m and cultured at 37°C on agar plate overnight. A single colony was picked and transferred into 10 mL LB to shake at 37°C, 225 rpm overnight. On next day, all 10 mL culture was transferred into 1 L LB to shake at 37°C, 225 rpm until OD=0.6. 1 mL 1 M IPTG (Sangon, Cat# A420415) was added into the culture and shaken at 37°C, 225 rpm for 3 hours. Bacteria were pelleted down at 6000 g, 20 min. The pellet was resuspended in 35 mL buffer 1 [50 mM Tris-HCl, pH 8.0, 100 mM NaCl, 1 mM dithiothreitol (DTT, Sangon, Cat# A620058-0005), 5% Triton X-100 (Sangon, Cat# 110694-0500A), 1 mM EDTA], and sonicated in an ice water bath (2 min sonication plus 2 min rest, repeat four times), followed pelleted down at 7500 rpm, 20 min. The pellet was resuspended in 50 mL buffer 2 (50 mM Tris-HCl, pH 8.0, 100 mM NaCl, 1 mM EDTA), sonicated in ice water bath, 2 min sonication plus 2 min rest, repeat four times and pelleted down at 7500 rpm, 15 min. This step was repeated one more time. The pellet was dissolved in buffer 3 [8 M urea (Sangon, Cat# A600148-0002), 50 mM Tris-HCl pH 8.0, 10 mM EDTA, 10 mM DTT] and rotated at 4°C overnight. The debris was pelleted down at 6000 g, 30 min and the supernatant was collected. The concentration of supernatant containing dissolved inclusion bodies was measured on Nanodrop and evaluated on SDS-PAGE (Beyotime, Cat# P0012AC).

### Refolding of pMHC

500 mL refolding buffer was prepared [100 mM Tris buffer pH 8, 400 mM arginine (Sangon, Cat# A600206-0500), 5 M urea, 0.5 mM oxidized glutathione (Sangon, Cat# A610228-0005), 5 mM reduced glutathione (Sangon, Cat# A100399-0005), 2 mM EDTA].

5 mg peptide was dissolved in DMSO and added into refolding buffer. After mixing for one hour, 15 mg MHC heavy chain inclusion body and 15 mg β2m inclusion body were mixed and added into the refolding buffer drop wisely. The refolding buffer was kept stirring for one hour. The refolding buffer was poured into dialysis tubing and dialyzed against 10 L 10 mM Tris buffer pH 8.0. The dialysis buffer was changed every 12 hours and repeated four times. DEAE-cellulose (Santa Cruz Biotechnology, Cat# sc-211213) was equilibrated in 10 mM Tris buffer pH 8.0. The refolded protein was flowed through DEAE-cellulose by gravity twice. The refolded pMHC was eluted in 30 mL 10 mM Tris buffer pH 8 containing 0.5 M NaCl. The eluted pMHC protein was concentrated at 4000g, 20 min, and was buffer exchanged with 10 mM Tris buffer pH 8.0. The pMHC protein might be biotinylated upon experimental requirement. The pMHC protein was purified by gel filtration using a Superose 200 10/300GL size exclusion column (Cytiva) with a running buffer containing 20 mM HEPES pH 7.5, and 150 mM NaCl. Subsequently, the peak fractions were collected and concentrated for further use.

### Catch bond measurement

#### (1) Preparation and Functionalization of DNA Handles

Double-stranded DNA handles of approximately 3,500 bp were generated by PCR using terminally modified primers, introducing digoxigenin (DIG) and amino (NH ) modifications at opposite ends of the DNA fragments. Following PCR purification, monomeric streptavidin (SA) was conjugated to the amino-modified terminus of the DNA handles via glutaraldehyde-mediated coupling. The resulting SA-functionalized DNA handles were subsequently purified by desalting to remove unreacted reagents and low-molecular-weight reaction byproducts.

#### (2) Preparation of pMHC-Functionalized Beads

Anti-digoxigenin-coated polystyrene beads (DIGP-08-2, 0.7–0.9 μm in diameter; Spherotech) were used for optical trapping. The beads were washed twice with phosphate-buffered saline (PBS) containing 0.02% Tween-20 (PBST) and subsequently incubated with streptavidin (SA)-functionalized DNA handles for 1 h at room temperature, allowing immobilization of the DNA handles on the bead surface through specific DIG–anti-DIG interactions. Following three washes with PBST, the beads were incubated with the corresponding biotinylated peptide–major histocompatibility complex (pMHC) molecules for 30 min at room temperature to facilitate their attachment to the distal ends of the DNA handles via streptavidin–biotin interactions. Biotinylated bovine serum albumin (biotin-BSA) was then added, and the beads were incubated for an additional 30 min at room temperature to block residual unoccupied binding sites. The functionalized beads were subsequently washed twice with PBST and diluted 10-fold before use in bond lifetime measurements.

#### (3) Coverslip Preparation and Immobilization of SKW3 Cells

Glass coverslips were sonicated for 5 min in an ethanolic NaOH cleaning solution (nominal concentration, approximately 5 M; prepared by adding 30 g of NaOH to 150 mL of absolute ethanol), thoroughly rinsed with ethanol and deionized water, and air-dried. The cleaned coverslips were coated with 1.5% poly-L-lysine for 1 h at room temperature and subsequently assembled into flow chambers.

SKW3 cells expressing the indicated TCR variants were harvested during logarithmic growth and adjusted to a concentration of approximately 2 × 10 cells/mL. A 40 μL aliquot of the cell suspension was introduced into each flow chamber and incubated at 37°C for 10 min to allow cell adhesion to the coverslip surface. The chamber was then rinsed with 40 μL of Dulbecco’s phosphate-buffered saline (DPBS), followed by the addition of 20 μL of the pMHC-functionalized bead suspension.

#### (4) Optical Tweezer-Based Measurements of Force-Dependent Bond Lifetimes

Force-dependent bond lifetimes between cell-surface TCRs and their corresponding biotinylated pMHC ligands were measured using a C-Trap optical tweezers system (LUMICKS) with a single-molecule measurement approach on isolated cells (SMSC).

All measurements were performed at room temperature in DPBS. Individual pMHC-functionalized beads were captured in an optical trap and positioned adjacent to immobilized SKW3 cells to facilitate interactions between bead-bound pMHC molecules and cell-surface TCRs. The typical contact duration was approximately 10 s, with the contact time and force adjusted according to preliminary experiments for each TCR–pMHC pair.

Upon formation of a molecular tether, the sample stage was displaced relative to the optical trap to apply tensile force to the TCR–pMHC interaction. The applied force was increased to a predefined setpoint and maintained using force-clamp feedback control until bond rupture occurred. Measurements were performed at nominal forces of 5, 10, 15, and 20 pN, and the corresponding force–time traces were recorded.

Only one bond lifetime measurement was performed per cell, with a different cell used for each measurement event. Three independent experiments were conducted.

#### (5) Bond Lifetime Determination and Data Analysis

Optical tweezer data were analyzed using Lakeview software (version 1.4.2, LUMICKS). For each force–time trace, the onset of the stable force plateau after the applied force reached the target setpoint was defined as the beginning of the bond lifetime measurement. The endpoint was defined as the moment of bond rupture, identified by an abrupt decrease in the measured force at the end of the plateau. Bond lifetime was calculated as the time interval between these two points, excluding the initial force-loading phase.

Force–lifetime curves were generated by plotting the measured bond lifetimes as a function of applied force to characterize the force dependence of TCR–pMHC interactions and assess their catch-bond behavior.

### Statistical analysis

Student *t*-tests were performed using GraphPad Prism.

## Acknowledgement

X.Z. is supported by Innovative Drug Research and Development National Science and Technology Major Project (2026ZD1805700), the Strategic Priority Research Program of the Chinese Academy of Science (grant No. XDB0990000), National Natural Science Foundation of China (grant No. 82350107). This work is supported by the National Natural Science Foundation of China (grant no. 22573043, 22203089) to A. W. and the LiaoNing Revitalization Talents Program (No. XLYC2402023) to G. L.

## Author contributions

X.Z., Siqi.W. conceived the project. Siqi.W., X.Z. wrote the manuscript with inputs from all the authors. Siqi. W., L.L, M.P., B.P., M.F., Y.W., J.L. did molecular cloning, TCR activation assay, and protein expression. Sifan. W., L.C., Z.Y., B.S., J.C. did catch bond measurement. A.W., G.L. did molecular dynamic simulations. Siqi. W., M.F., L.L. did molecular dynamic simulations graphing. L.L did cross-reactivity assay. Siqi. W. performed structural analysis. Z.Y. did 1G4 histidine scanning. X.W. did structural analysis-related graphing. X.Z. obtained the funding and supervised the research.

---

**Figure S1.**
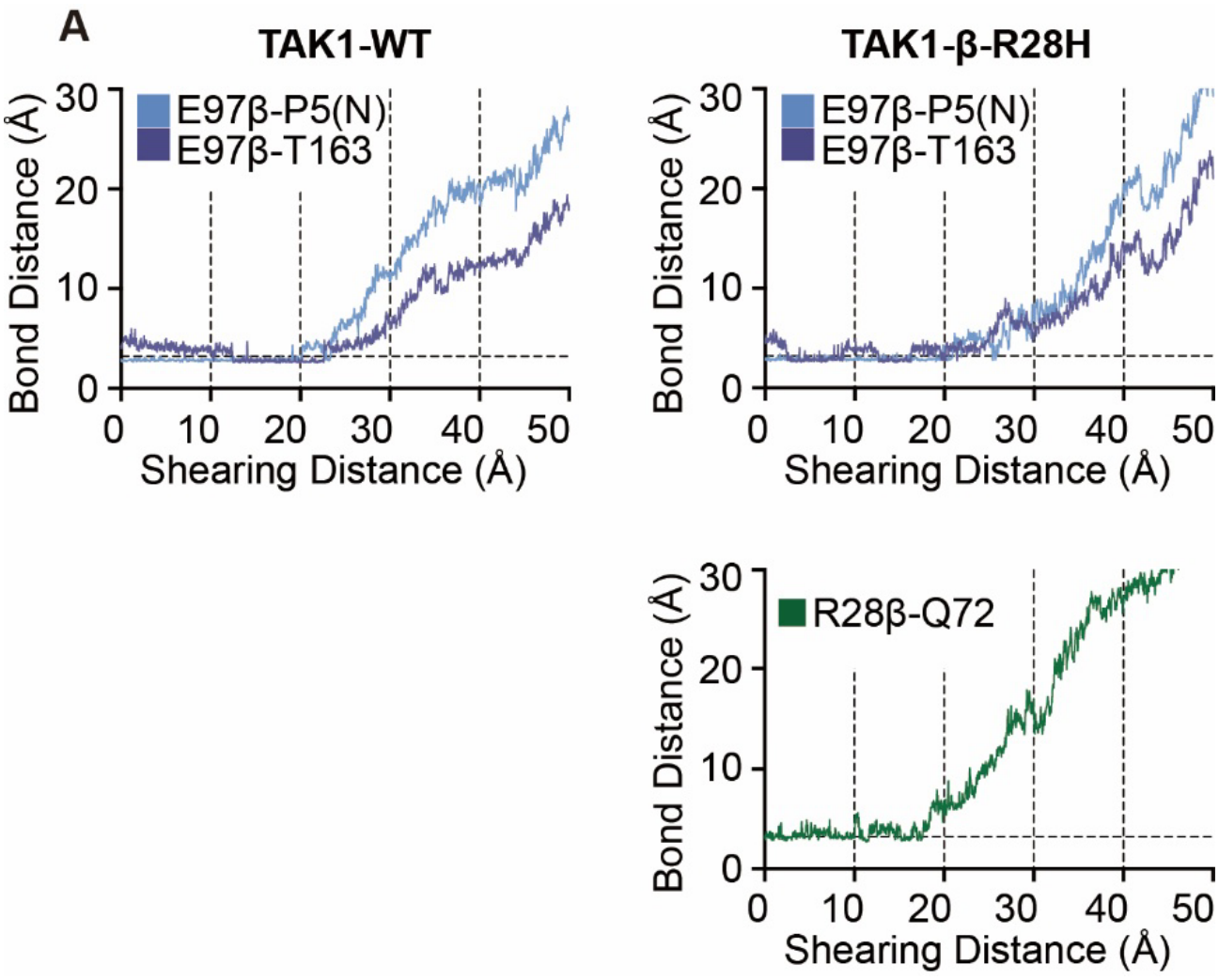
SMD simulations of TAK1 TCR variants interacting with HLA-A24-WT1. (A) Bond distance versus shearing distance plots for the interactions between TAK1 TCR (WT or β-R28H) and HLA-A24-WT1 under force in the -x directions. Horizontal gray dashed lines indicate the equilibrium distance for each bond.

**Figure S2.**
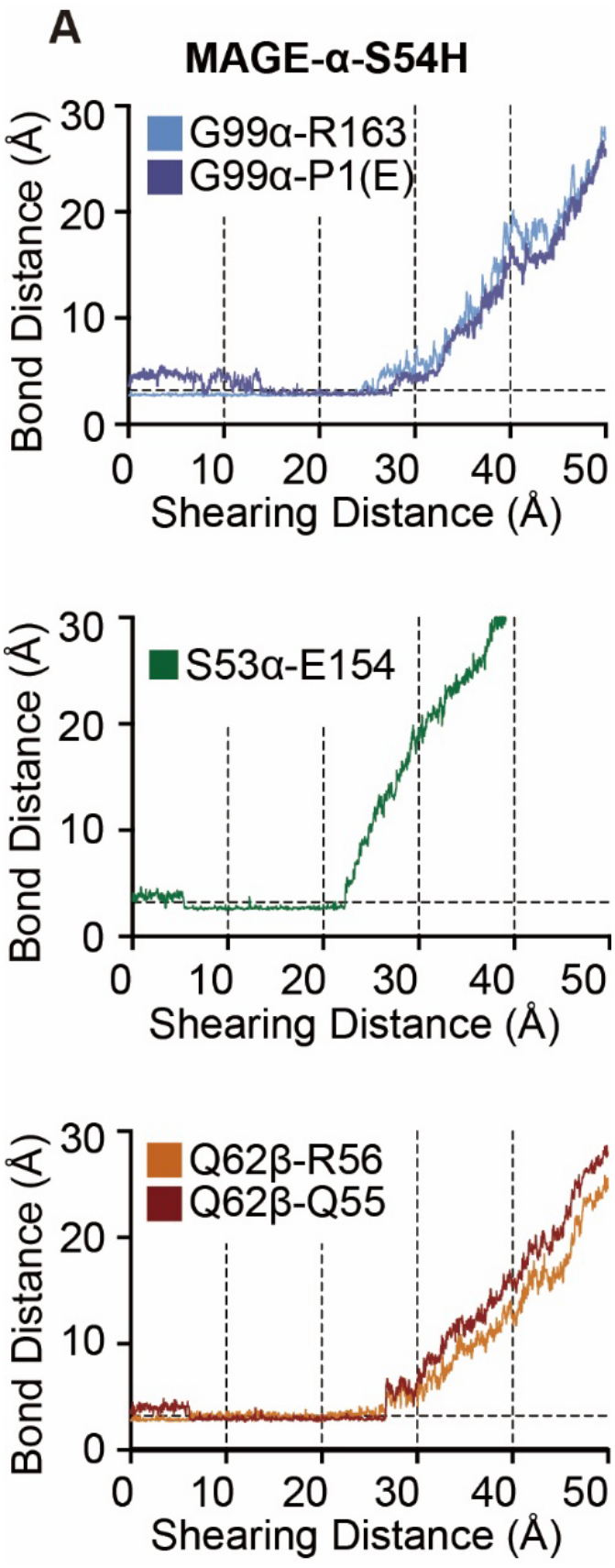
SMD simulations of MAGE TCR α-S54H variants interacting with HLA-A1-MAGEA3. (A) Bond distance versus shearing distance plots for the interactions between MAGE TCR (WT or α-S54H) and HLA-A1-MAGEA3 under force in the -x direction. Horizontal gray dashed lines indicate the equilibrium distance for each bond.

**Figure S3.**
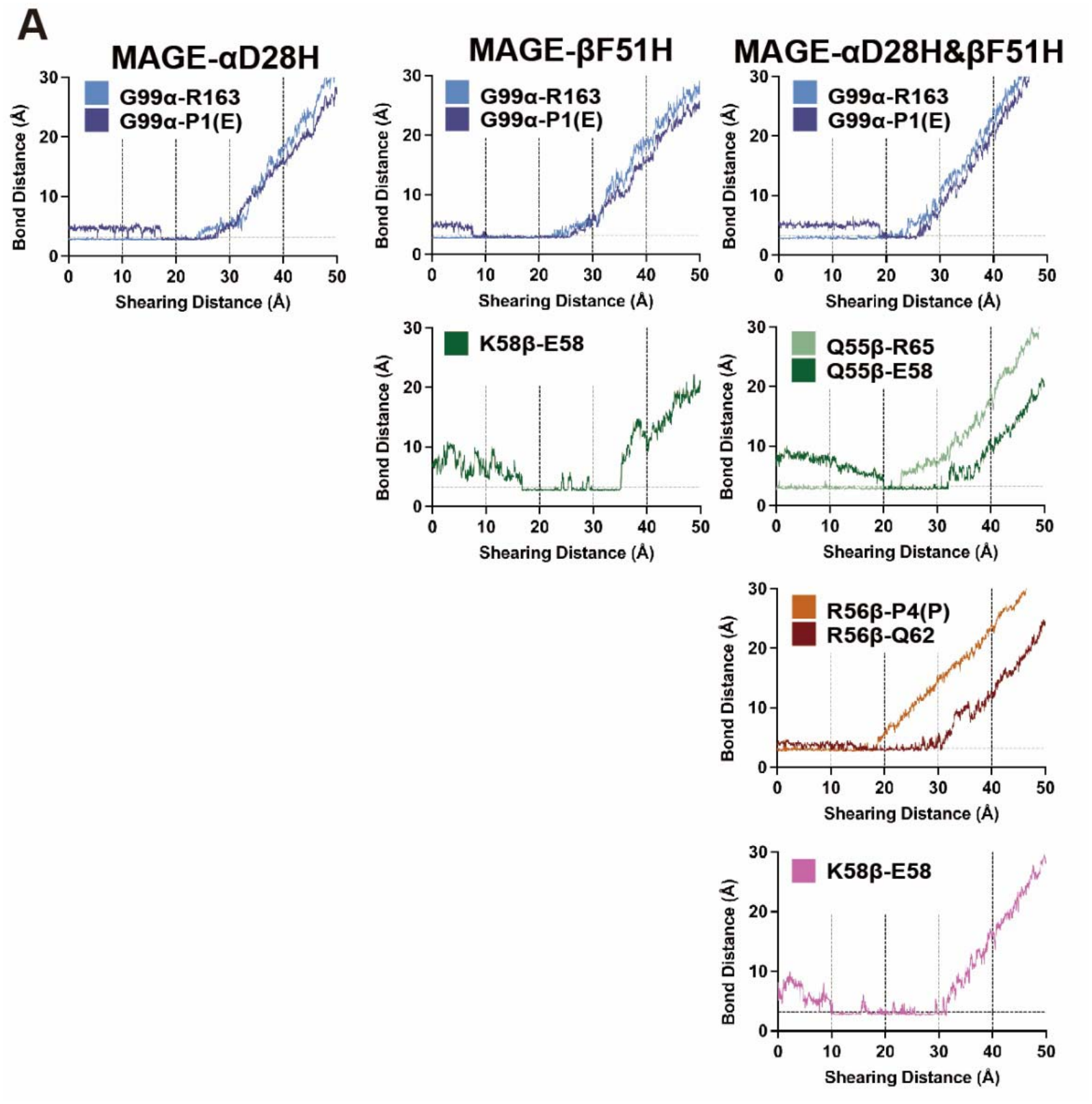
SMD simulations of MAGE TCR His-engineered variants interacting with HLA-A1-MAGEA3. (A) Bond distance versus shearing distance plots for the interactions between MAGE TCR (WT, α-D28H, β-F51H, or α-D28H&β-F51H) and HLA-A1-MAGEA3 under force in the -x direction. Horizontal gray dashed lines indicate the equilibrium distance for each bond.

**Figure S4.**
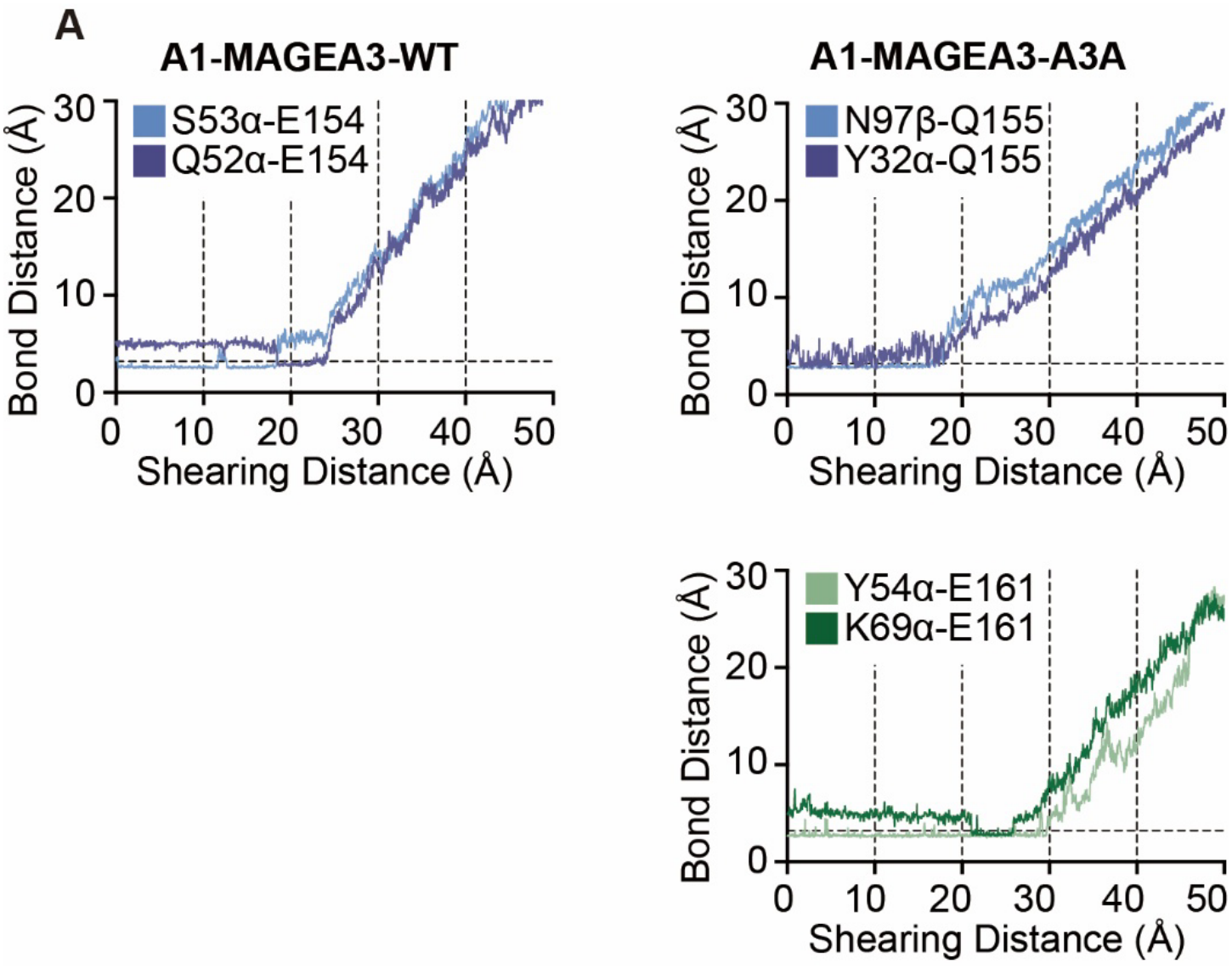
SMD simulations of A3A TCR interacting with HLA-A1-MAGEA3. (A) Bond distance versus shearing distance plots for the interactions between MAGE TCR (WT or A3A) and HLA-A1-MAGEA3 under force in the -y direction. Horizontal gray dashed lines indicate the equilibrium distance for each bond.

**Figure S5.**
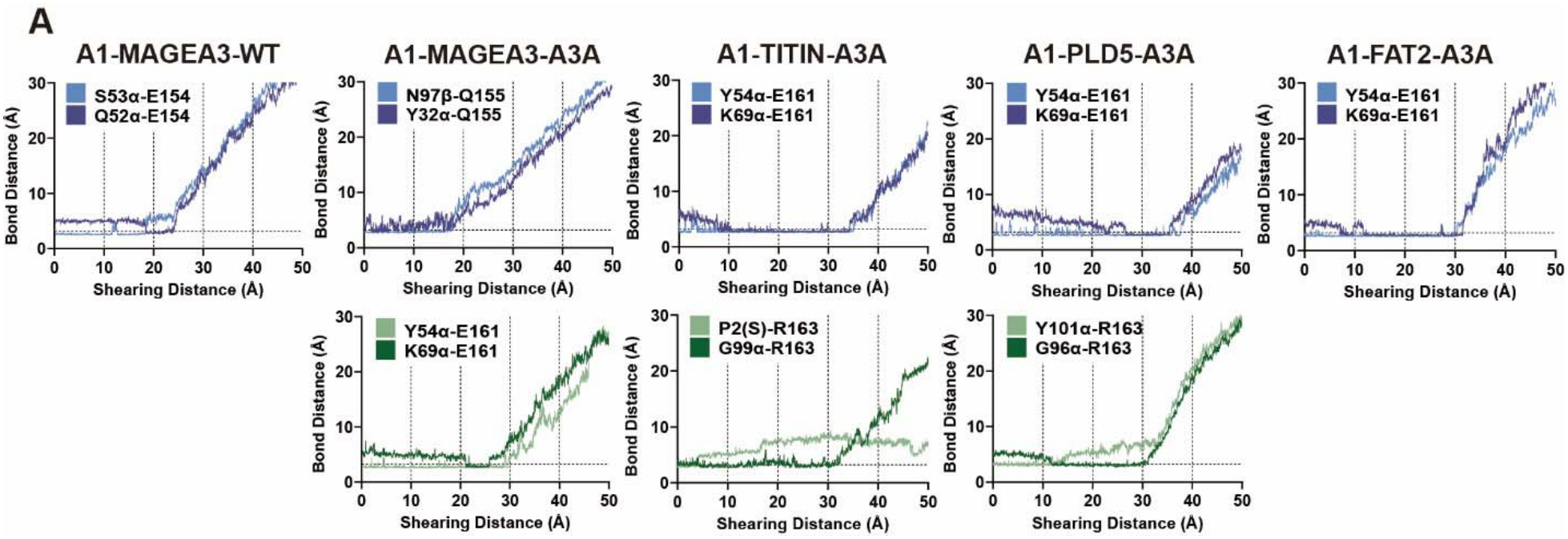
SMD simulations of MAGE TCR interacting with HLA-A1 presenting MAGEA3 or off-target peptides. (A) Bond distance versus shearing distance plots for the interactions between MAGE TCR (WT or A3A) and HLA-A1 presenting MAGEA3, as well as A3A with off-target peptides (TITIN, PLD5, or FAT2), under force in the -y direction. Horizontal gray dashed lines indicate the equilibrium distance for each bond.

**Figure S6.**
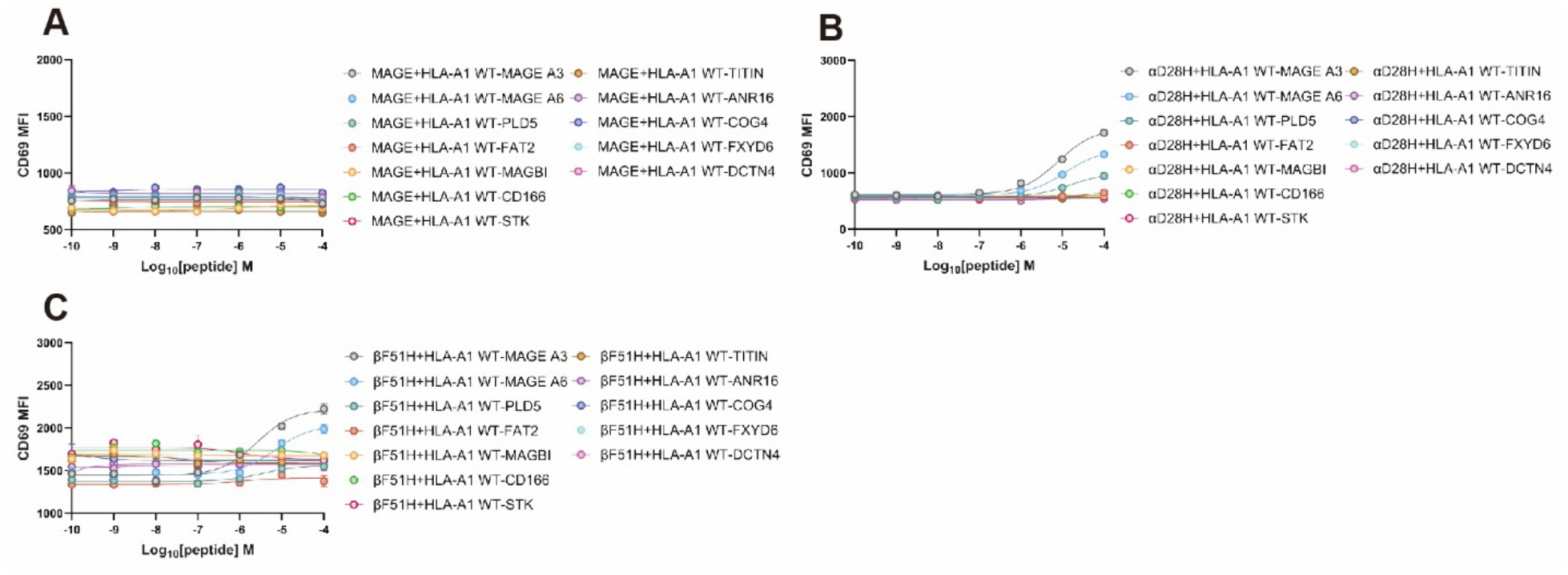
Off-target toxicity and cross-reactivity profiles of MAGE TCR variants against a panel of 12 A3A-agonist peptides. (A) Activation of TCR-transduced SKW3 cells expressing MAGE WT TCR against a panel of 12 A3A-agonist peptides. (B) Activation of TCR-transduced SKW3 cells expressing the MAGE TCR α-D28H single mutant against t against a panel of 12 A3A-agonist peptides. (C) Activation of TCR-transduced SKW3 cells expressing the MAGE TCR β-F51H single mutant against a panel of 12 A3A-agonist peptides. Data are representative of three experiments. Data are shown as means ± SD of technical triplicates

**Figure S7.**
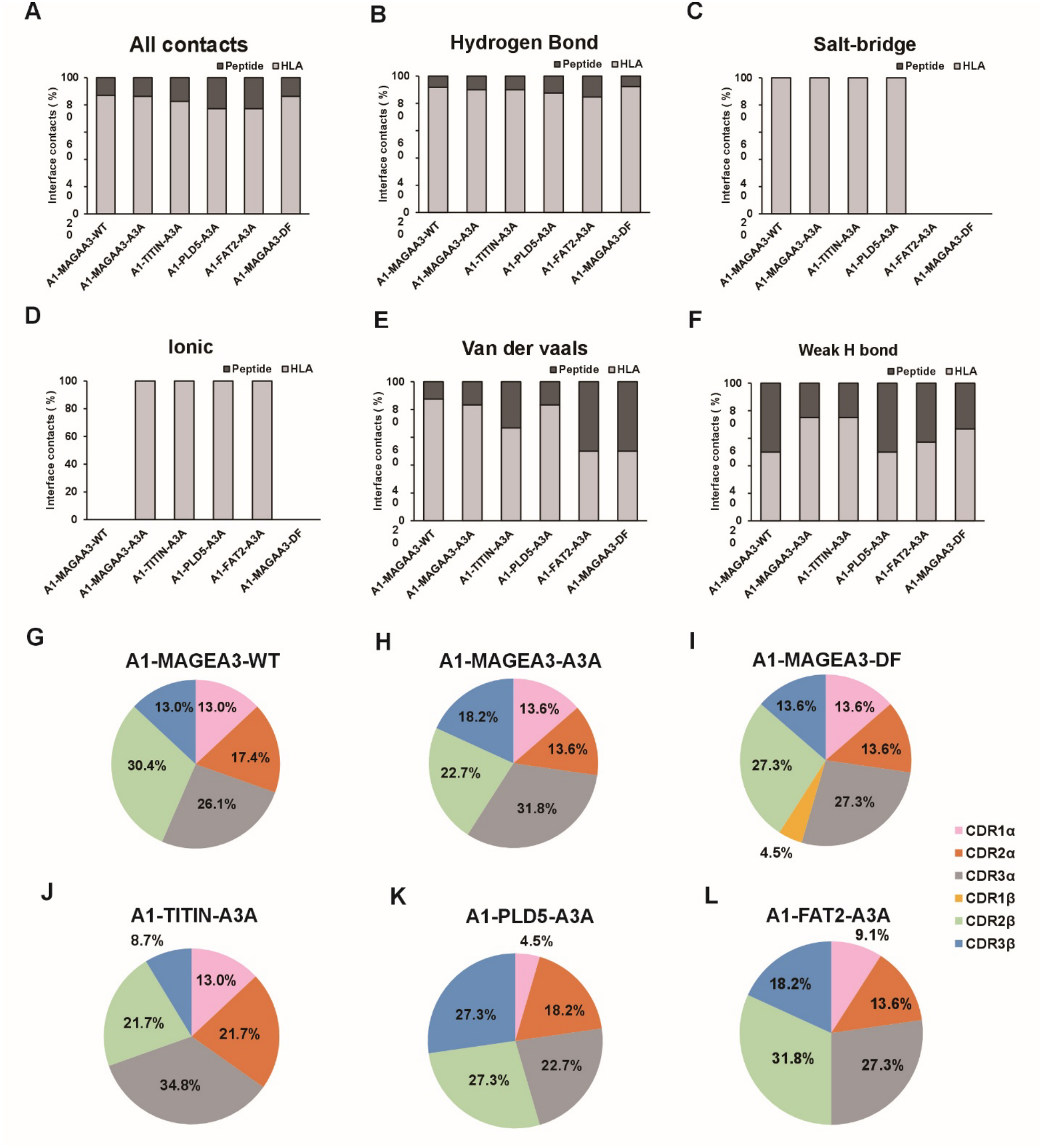
Static interaction profiling of the TCR-pHLA interfaces. (A-F) ChimeraX was used to identify all contacts that contribute to the TCR/pHLA interface, using the predicted structures of WT, A3A (complexed with MAGEA3 or off-target peptides), and α-D28H&β-F51H. Of all the contacts, we calculated the percentage contribution of TCR/peptide (dark grey) versus TCR/HLA interactions (light grey). (G-L) Contribution of CDR loops towards the TCR/peptide-HLA-A1 interface, displayed as a percentage of all the contacts formed between the respective TCRs and HLA-A1 presenting MAGEA3 or off-target peptides.

**Figure S8.**
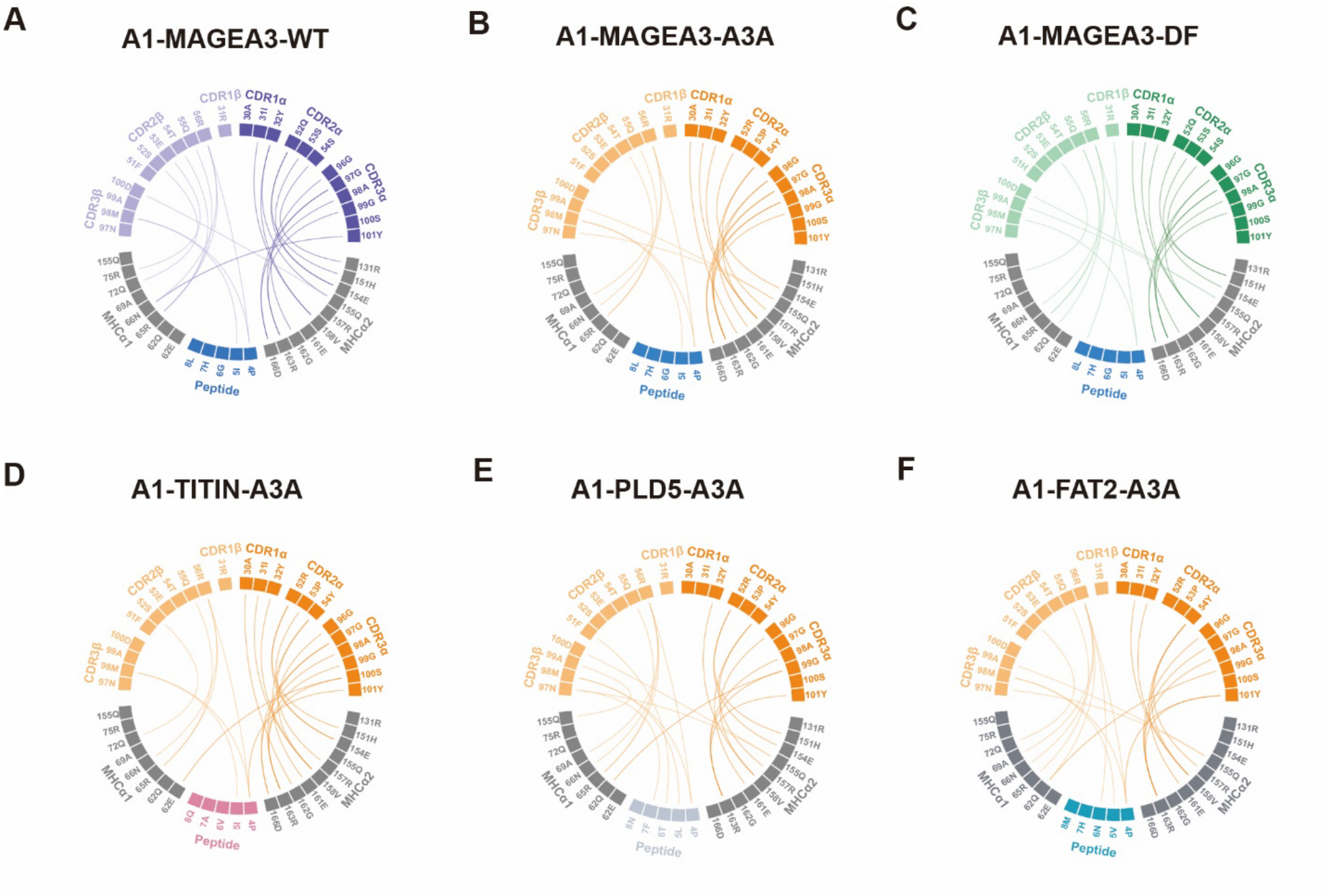
Static interaction networks of the TCR-pMHC complexes. (A-F) Chord diagrams illustrating the specific static interactions for the respective TCR-pMHC complexes, including the MAGE WT TCR, A3A, and α-D28H&β-F51H variants complexed with MAGEA3 or off-target peptides (TITIN, PLD5 and FAT2). The connections represent the interaction networks between the TCR CDR loops, HLA backbone, and peptide residues.

**Figure S9.**
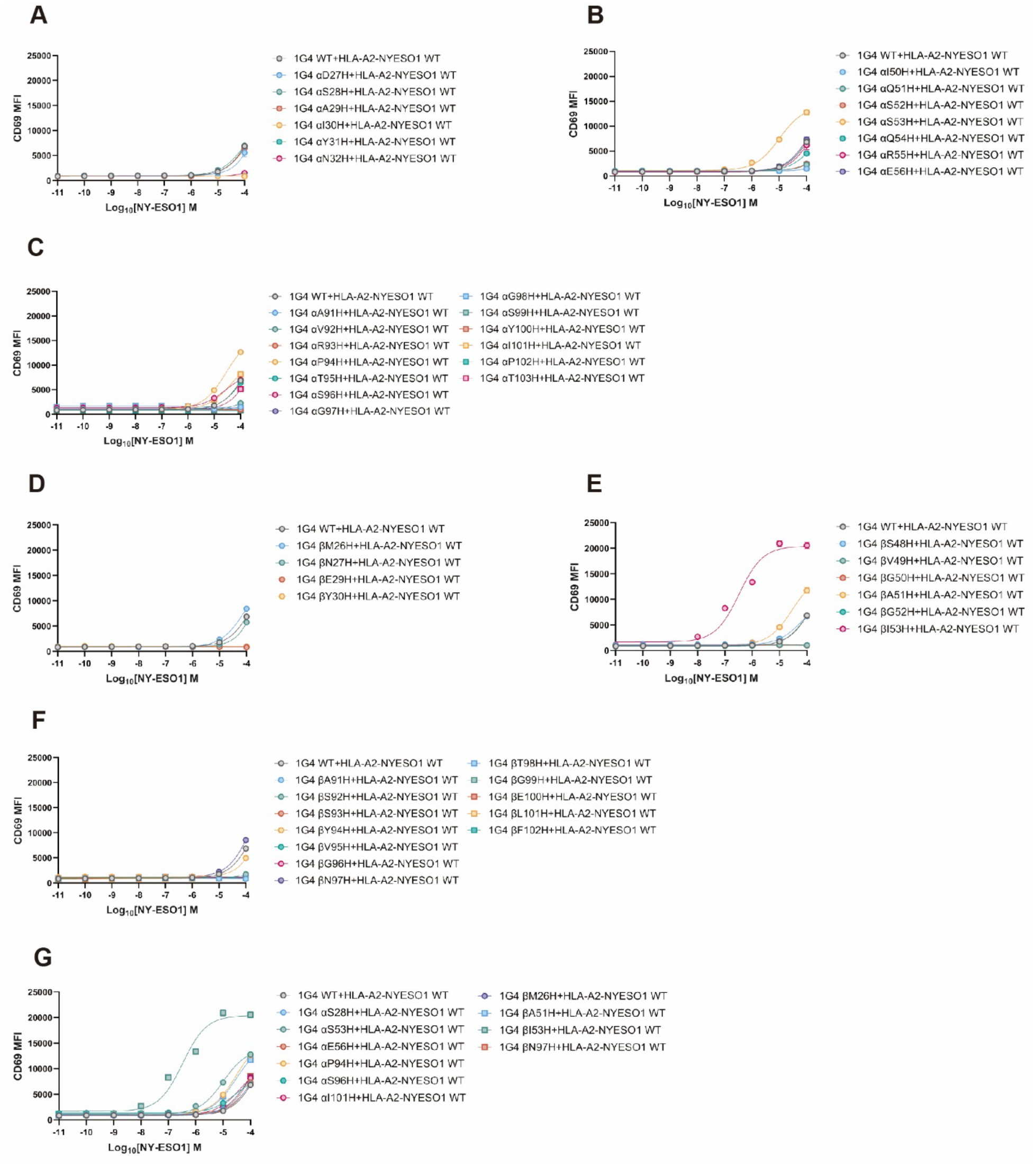
Experimental screening of histidine-engineering hotspots across the CDR loops of the 1G4 TCR. (A-F) Activation of TCR-transduced SKW3 cells expressing individual histidine-scanning variants against titrated HLA-A2-NYESO1 peptide, analyzed by CD69 upregulation. The panels represent the scanning results for CDR1α (A), CDR2α (B), CDR3α (C), CDR1β (D), CDR2β (E), and CDR3β (F), respectively. (G) Summary of the top 10 hotspot residues derived from the combined screening of both the α and β chains. Data are representative of two independent experiments.

**Table S1.** SMD-derived dynamic interactions formed by MAGE WT TCR, A3A, and α-D28H&β-F51H variants. This table lists the de novo interactions (including hydrogen bonds and salt bridges) formed during the forced dissociation of the MAGE WT TCR, A3A, and α-D28H&β-F51H complexed with HLA-A1-MAGEA3. The data detail the specific interacting residues, the shearing directions (±x, ±y), and the interaction types.

| A1-MAGEA3-WT |  | A1-MAGEA3-A3A |  | A1-MAGEA3-DF |  |
| Interaction | Position | Interaction | Position | Interaction | Position |
|---|---|---|---|---|---|
| βR56-R65 | y-pos | βN97-G6(P) | x-pos | βN97-G6(P) | x-pos |
| βT54-K68 | y-pos | βR56-Q62 | x-pos | βD100-K146 | x-pos |
| αQ52-E154 | y-neg | βR31-Y9(P) | x-pos | αQ52-V150α | x-pos |
|  |  | βK58-E58 | x-neg | βR56-Q62 | x-neg |
|  |  | βR56-Q62 | x-neg | βQ55-E58 | x-neg |
|  |  | βQ55-E58 | x-neg | αG99-E1(P) | x-neg |
|  |  | βK58-E58 | y-pos | βS52-Q72 | y-pos |
|  |  | βR56-R65 | y-pos | αQ52-E154 | y-neg |
|  |  | K69-E161 | y-neg |  |  |
|  |  | αY32-Q155 | y-neg |  |  |

**Table S2.**
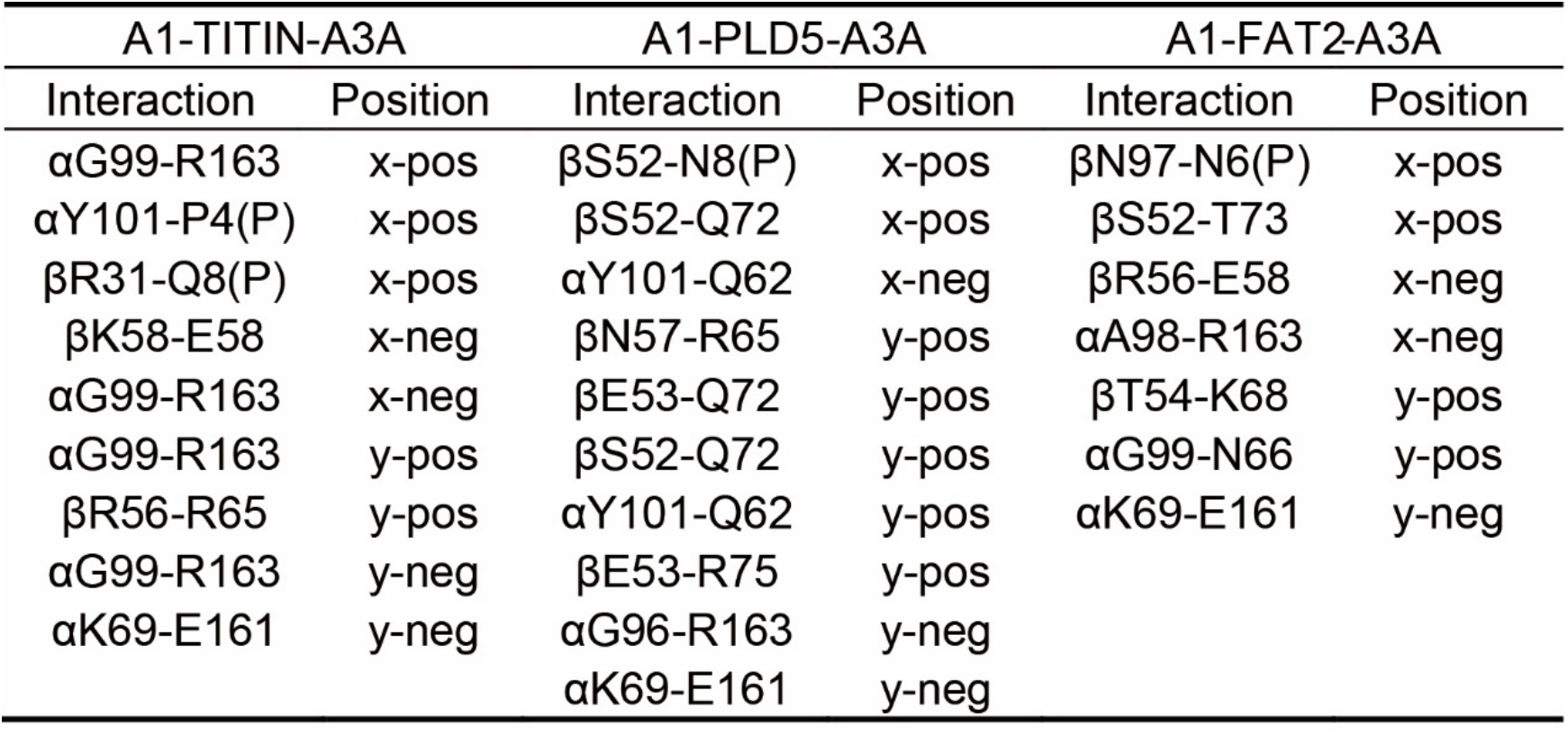
SMD-derived dynamic interactions formed by A3A TCR against off-target peptides. This table lists the de novo interactions (including hydrogen bonds and salt bridges) formed during the forced dissociation of the A3A TCR complexed with HLA-A1 presenting off-target peptides (TITIN, PLD5, and FAT2). The data detail the specific interacting residues and the shearing directions.

**Table S3.** AF3-predicted static interfacial interactions for MAGE WT TCR, A3A, and α-D28H&β-F51H complexes. This table summarizes the specific static interactions identified at the TCR-pMHC interface for the MAGE WT TCR, A3A, and α-D28H&β-F51H variants bound to HLA-A1-MAGEA3. The interaction types include van der Waals (vdW) forces, hydrogen bonds, weak hydrogen bonds, salt bridges, and cation-π interactions, mapped between the TCR, HLA backbone, and peptide.

| A1-MAGEA3-WT | A1-MAGEA3-A3A | A1-MAGEA3-DF |
|---|---|---|
| αY32-Q155 | αY32-V158 | αY32-V158 |
| αY32-V158 | αI31-V158 | αI31-V158 |
| αI31-V158 | αA30-G162 | αA30-G162 |
| αS54-R131 | αR52-E154 | αR52-E154 |
| αQ52-H151 | αY54-R157 | αY54-R157 |
| αQ52-E154 | αY54-E161 | αY54-E161 |
| αS53-E154 | αG96-V158 | αG96-V158 |
| αG96-G162 | αG96-R163 | αG96-R163 |
| αG97-D166 | αG97-R163 | αG97-R163 |
| αA98-D166 | αG99-R163 | αG99-R163 |
| αG97-R163 | αA98-D166 | αA98-D166 |
| αY101-N66 | αA98-R163 | αA98-R163 |
| αG99-R163 | αG97-D166 | αG97-D166 |
| βR56-R65 | βT54-R65 | βT54-R65 |
| βT54-R65 | βQ55-R65 | βQ55-R65 |
| βQ55-R65 | βR56-A69 | βR56-A69 |
| βR56-N66 | βR56-N66 | βR56-N66 |
| βS52-Q72 | βA99-Q155 | βA99-Q155 |
| βE53-R75 | βN97-Q155 | βN97-Q155 |
| βD100-Q155 | βR56-P4(P) | βR56-P4(P) |
| βR56-P4(P) | βM98-P4(P) | βM98-P4(P) |
| βM98-P4(P) | βM98-P5(I) | βM98-P5(I) |
| βM98-P5(I) |  |  |

**Table S4.** AF3-predicted static interfacial interactions for A3A TCR complexed with off-target. This table summarizes the specific static interactions at the interface of the A3A TCR bound to HLA-A1 presenting off-target peptides (TITIN, PLD5, and FAT2). The listed interaction types include van der Waals (vdW) forces, hydrogen bonds, weak hydrogen bonds, salt bridges, and cation-π interactions, distinguishing between HLA backbone and peptide contacts.

| A1-TITIN -A3A | A1-PLD5-A3A | A1-FAT2-A3A |
|---|---|---|
| αY32-V158 | αY32-V158 | αY32-V158 |
| αI31-V158 | αR52-H151 | αR52-H151 |
| αA30-G162 | αR52-E154 | αR52-E154 |
| αR52-H151 | αY54-R157 | αY54-R157 |
| αR52-E154 | αY54-E161 | αY54-E161 |
| αP53-E154 | αG99-Q62 | αG99-Q62 |
| αY54-R157 | αG96-V158 | αG96-V158 |
| αY54-E161 | αA98-R163 | αA98-R163 |
| αS100-E62 | αG99-R163 | αG99-R163 |
| αG96-V158 | αY101-R163 | αY101-R163 |
| αG97-R163 | βR56-R65 | βR56-R65 |
| αG99-R163 | βQ55-R65 | βQ55-R65 |
| αS100-R163 | βR56-A69 | βR56-A69 |
| αG97-D166 | βR56-N66 | βR56-N66 |
| αA98-D166 | βD100-Q155 | βD100-Q155 |
| βR56-R65 | βN97-Q155 | βN97-Q155 |
| βQ55-R65 | βA99-Q155 | βA99-Q155 |
| βR56-N66 | βR56-P4(P) | βR56-P4(P) |
| βS52-Q72 | βF51-P6(T) | βF51-P6(T) |
| αY101-P4(P) | βM98-P4(P) | βM98-P4(P) |
| βR56-P4(P) | βN97-P7(F) | βN97-P7(F) |
| βM98-P4(P) | βM98-P5(L) | βM98-P5(L) |
| βM98-P5(I) |  |  |

